# IHO1 stimulates meiotic recombination initiation by SPO11–TOP6BL complexes

**DOI:** 10.64898/2026.12.02.770630

**Authors:** Lyuqin Zheng, Tao Li, Yan Wang, Zhi Zheng, Roksana Azad, Ahmad Alsomali, Dinshaw J. Patel, Scott Keeney

## Abstract

Meiotic recombination is initiated by SPO11, which generates DNA double-strand breaks (DSBs) via a topoisomerase-like mechanism that requires SPO11 dimerization and the support of multiple accessory proteins in vivo. Among these supports, IHO1 (Interactor of HORMAD1) is a conserved, essential SPO11 partner whose biochemical functions have remained obscure. Here we report that purified full-length mouse IHO1 stimulates DNA cleavage by SPO11–TOP6BL complexes in vitro. Multiple lines of evidence indicate that stimulation occurs through direct, TOP6BL-dependent physical interactions that promote formation of the catalytically competent SPO11 dimer, rather than by enhancing the intrinsic activity of pre-formed dimers. We further show that TOP6BL has two distinct biochemical roles: it enables IHO1-dependent stimulation, and it independently enhances SPO11 affinity for DNA, thereby enforcing a kinetic DNA-binding trap that restrains SPO11 activity in the absence of other accessory factors. We also present cryo-EM structures of mammalian SPO11–TOP6BL bound to DNA, providing a detailed blueprint of SPO11–DNA interactions. These findings illuminate the mechanistic framework behind assembly and control of the meiotic DSB-forming machinery.

## Introduction

Meiotic recombination is initiated by DNA double-strand breaks (DSBs) made by SPO11, an evolutionary relative of the DNA-cleaving A subunit (Top6A) of archaeal topoisomerase VI (Topo VI)^1,2^. DSBs are essential for meiosis in mammals but are also inherently dangerous^3^, so SPO11 is tightly controlled. Key control elements include the limited ability of SPO11 to form catalytically competent dimers on its own and essential partner proteins that support SPO11 activity^4,5^, but the underlying mechanisms are poorly understood.

DNA strand breakage requires an active-site tyrosine in the winged helix (WH) domain of one SPO11/Top6A to engage the Mg^2+^-coordinating Toprim domain of another, so DSB formation requires dimerization to form two hybrid active sites (**Extended Data Fig. 1a**)^6-8^. (We will use dimer and monomer to refer to the oligomeric state of SPO11 irrespective of the number of other proteins.) In Topo VI, there are also two Top6B subunits, each of which has a GHKL-type ATPase domain that provides an ATP-regulated dimer interface^9-11^. Eukaryotic Top6B-like proteins either lack a GHKL domain entirely (e.g., yeast Rec102) or have a degenerate version lacking ATP binding (e.g., mammalian TOP6BL)^6,12-15^.

Yeast and mouse SPO11 proteins dimerize poorly compared to Top6A^6-8,15-17^. This weak intrinsic dimerization, combined with high affinity, low off-rate binding to duplex DNA, creates a kinetic trap that restrains SPO11 activity under substrate-replete conditions by keeping most DNA-bound complexes monomeric^6,8^. Cleavage efficiency can be improved with substrates that favor dimer assembly (e.g., short oligonucleotides with preferred cleavage sequence) or by artificially tethering SPO11–TOP6BL complexes together^6^, underscoring that formation of a catalytically competent dimer on DNA is a rate-limiting step.

In vivo, SPO11 requires multiple partner proteins^5,18,19^. Of these, IHO1/Mer2 occupies a central node in the protein-interaction network that supports SPO11 activity: in yeast, Mer2 interacts with Rec114, Mei4, Mre11, and Spp1^20-26^, and mouse IHO1 interacts with REC114, ANKRD31, and MEI1^27-31^. IHO1/Mer2 also connects the DSB-forming machinery to meiotic chromosome axes via its interactions with HORMAD1/Hop1^23,29,30^.

IHO1 has a similar architecture to Mer2, with a coiled-coil domain flanked by intrinsically disordered regions (IDRs) that contain conserved short sequence motifs (SSMs) important for protein-protein interactions (**Fig. 1a**)^23,31-33^. AlphaFold3 predictions supported by small-angle x-ray scattering indicate that the IHO1/Mer2 coiled coils assemble as a parallel tetrameric bundle (**Fig. 1a**)^31,32^.

**Fig. 1.**
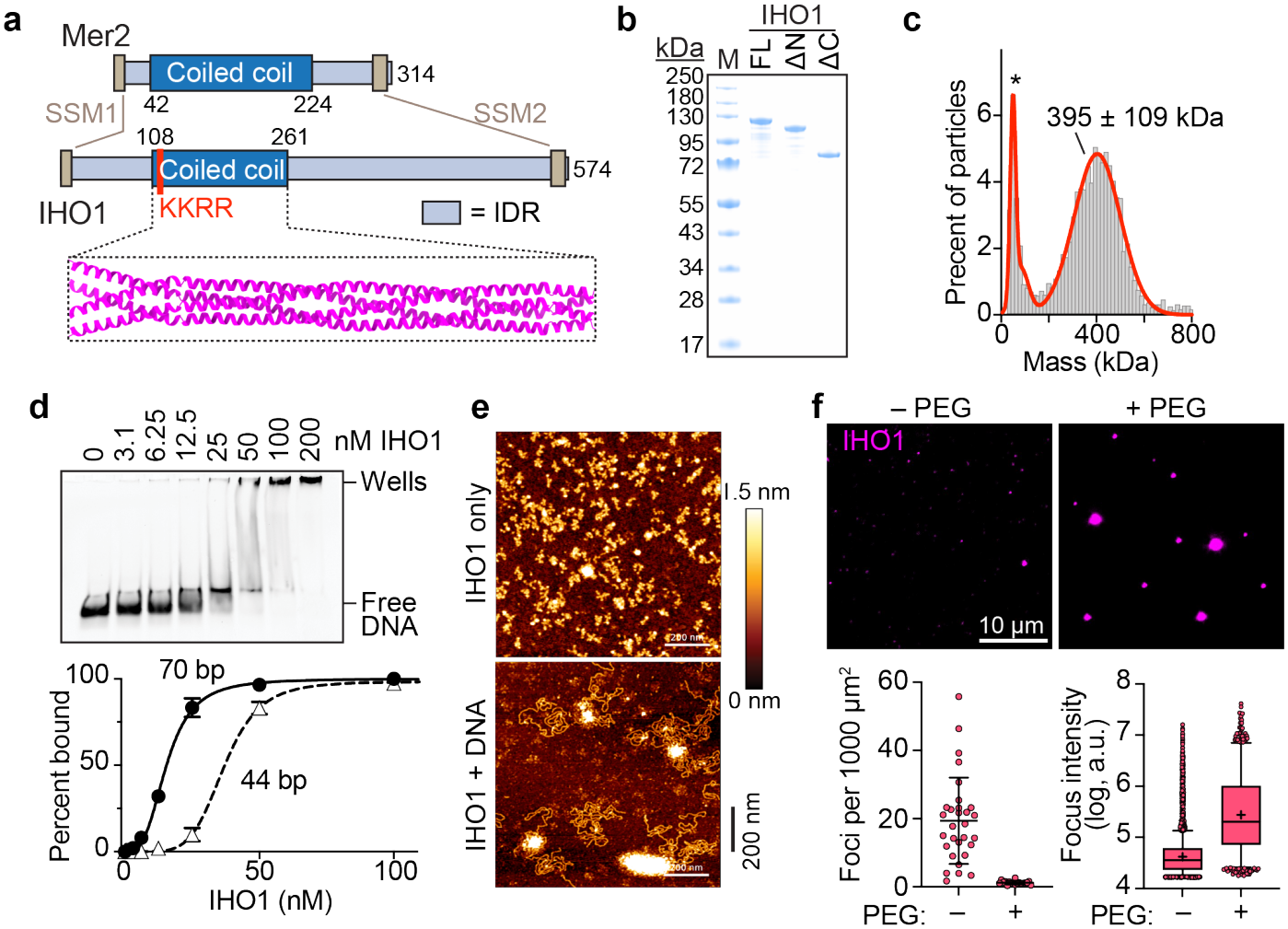
Mouse IHO1 purification and DNA-binding activity. **a**, Domain organization of mouse IHO1 and yeast Mer2 highlighting structural features including SSMs, the central coiled-coil domain, and a basic KKRR motif (residues 121–124). Ribbon diagram below shows an AlphaFold3 prediction of the tetrameric coiled-coil domain. **b**, Coomassie-stained SDS-PAGE of purified IHO1 (22.5 nM tetramer, 10 µl of each). All IHO1 preparations used in this study had N-terminal MBP and C-terminal FLAG tag fusions. FL, full-length. Mutant protein purifications were performed at least twice and wild type more than ten times with similar results. **c**, Mass photometry confirming tetrameric stoichiometry of MBP-IHO1-FLAG. Particle counts (gray bars), Gaussian fits (red lines), and fitted mean ± s.d. are shown (n = 2771 particles). Asterisk, background also present in blanks. **d**, EMSA of IHO1 binding to a Cy3/Cy5-labeled 70-bp duplex DNA substrate. Quantification (mean ± range of n = 2 experiments) is shown below in comparison to binding to a 44-bp substrate (**Extended Data Fig. 1c**). **e**, AFM images of IHO1 alone (top) and in the presence of plasmid DNA (bottom). **f**, Fluorescence imaging of Alexa594-labeled IHO1 mixed with plasmid DNA in the absence or presence of 5% PEG 8000. Quantification is shown below of focus number (points represent the focus density from each of n = 30 images; error bars show mean ± s.d.) and intensity (n = 9715 and 790 foci without and with PEG, respectively; for all box plots, the boxes show median and interquartile range (IQR), the whiskers show the 5^th^–95^th^ percentiles, “+” marks the mean, and values beyond the whiskers are plotted as individual points).

Higher order assemblies of IHO1/Mer2 and other proteins on DNA are proposed to cluster SPO11 complexes, thereby promoting dimerization^5^. This model is motivated in part by cooperative binding of yeast Mer2 to DNA in vitro, forming large nucleoprotein condensates that are stimulated by molecular crowding, are capable of co-assembling with Rec114–Mei4 complexes, and can recruit Spo11 core complexes (Spo11–Rec102–Rec104–Ski8)^34,35^. Similar to Mer2, IHO1 makes large immunostaining structures on chromosomes in vivo^20,29,30^, but while the coiled-coil domain of IHO1 by itself binds and bundles DNA duplexes, it cannot form condensates like full-length Mer2^32^, so which Mer2 biochemical properties are conserved in IHO1 is not known.

How IHO1 and TOP6BL support SPO11 activity at the molecular level is a central unresolved question. To address this, we purified full-length mouse IHO1; characterized its oligomeric state, DNA binding, and condensate formation; and tested its ability to stimulate DNA cleavage by purified SPO11–TOP6BL core complexes. We then compared DNA binding and cleavage behaviors of SPO11 alone vs. SPO11–TOP6BL and solved cryo-EM structures of monomeric SPO11–TOP6BL complexes bound to a DNA end. The results reveal a DSB-promoting activity for IHO1 in vitro, delineate multiple distinct biochemical roles for TOP6BL in supporting SPO11, and elucidate the evolutionary plasticity of SPO11 structure and its interactions with DNA.

## Results

### Mouse IHO1 tetramers form nucleoprotein condensates

We purified full-length mouse IHO1 bearing an N-terminal MBP tag and a C-terminal FLAG tag by sequential amylose affinity and anti-FLAG capture followed by size exclusion chromatography (SEC), after expression in cultured human cells (**Fig. 1b**). The protein eluted as a single, symmetric peak from SEC, and Coomassie blue staining of the peak fractions confirmed high purity (**Extended Data Fig. 1b**). Mass photometry showed a major species of ∼395 kDa (**Fig. 1c**), consistent with a tetrameric assembly (422 kDa predicted), and the SEC elution position was likewise consistent with an oligomeric assembly rather than a monomer or dimer (**Extended Data Fig. 1b**). Thus, as expected^31,32^, full-length mouse IHO1 is tetrameric in solution under the conditions used in this study.

IHO1 bound to short duplex DNA in electrophoretic mobility shift assays (EMSAs), displaying stronger binding to a 70 bp substrate (half-maximal binding at ∼15 nM) than to 44 bp (∼40 nM) (**Fig. 1d and Extended Data Fig. 1c**). The pattern of shifted material was heterogeneous. At intermediate IHO1 concentrations, DNA migrated as a diffuse smear or fuzzy band rather than as a single discrete complex, indicating that multiple protein–DNA stoichiometries or higher-order assemblies are formed. At higher concentrations, material accumulated near the top of the gel, consistent with formation of larger complexes (**Fig. 1d**).

Atomic force microscopy (AFM) imaging of IHO1 alone revealed elongated particles in small, irregular clusters, presumably loose groupings of individual tetramers, but in the presence of plasmid DNA, large multiprotein assemblies were readily observed, indicating condensate formation (**Fig. 1e**). To quantify condensation, we incubated fluorescently labeled IHO1 with DNA and imaged by epifluorescence microscopy (**Fig. 1f**). Numerous small foci formed readily under baseline conditions. Inclusion of polyethylene glycol (PEG) as a molecular crowding agent resulted in formation of fewer but markedly brighter foci, indicating consolidation into larger assemblies.

Deletion of the C-terminal half of the protein (IHO1-ΔC) strongly impaired focus formation under either standard or PEG-crowding conditions, whereas an N-terminal truncation (IHO1-ΔN) still formed condensates well (**Extended Data Fig. 1d**). These results explain why the isolated coiled-coil domain does not form condensates^32^. We also characterized a previously described mutation in which four basic residues in the IHO1 coiled coil (KKRR, residues 121–124; **Fig. 1a**) were replaced with alanines (**Extended Data Fig. 1e**)^32^. The mutation substantially reduced but did not entirely eliminate DNA binding (**Extended Data Fig. 1f**) and condensate formation in AFM experiments (**Extended Data Fig. 1g**). Thus, this basic patch contributes to DNA binding and condensation but is not the sole determinant in the full-length protein.

Collectively, our findings show that full-length IHO1 behaves similarly to Mer2^34^, including DNA length-dependent binding to short duplex substrates and formation of PEG-stimulated nucleoprotein condensates. These properties differ substantially from the isolated IHO1 coiled-coil domain reported previously, which was unable to form condensates and exhibited weaker DNA binding that was nearly completely dependent on the KKRR basic patch^32^. We infer that regions outside the coiled-coil domain contribute to DNA interaction and/or multivalent protein–DNA assembly.

### IHO1 stimulates DNA cleavage by SPO11–TOP6BL core complexes

Given that IHO1 is just one of several essential SPO11-accessory factors, we were surprised to find that it is sufficient on its own to enhance SPO11 DNA-cleavage activity. In our previously described assay^6^, cleavage of negatively supercoiled plasmid DNA by 60 nM SPO11–TOP6BL in the presence of Mn^2+^ is monitored over a time course by agarose gel electrophoresis (**Fig. 2a and Extended Data Fig. 2a**). Nicks and DSBs convert the supercoiled substrate to relaxed or linear DNA, respectively, and multi-cutting at later time points produces a smear of smaller fragments. Strand breakage proceeds with characteristic biphasic kinetics (**Fig. 2a**). An initial fast phase reflects rapid cleavage by dimeric SPO11–TOP6BL complexes pre-assembled on DNA before the reactions were started; the subsequent slower phase reflects rate-limiting formation of new dimers from monomeric complexes trapped on DNA^6^.

**Fig. 2.**
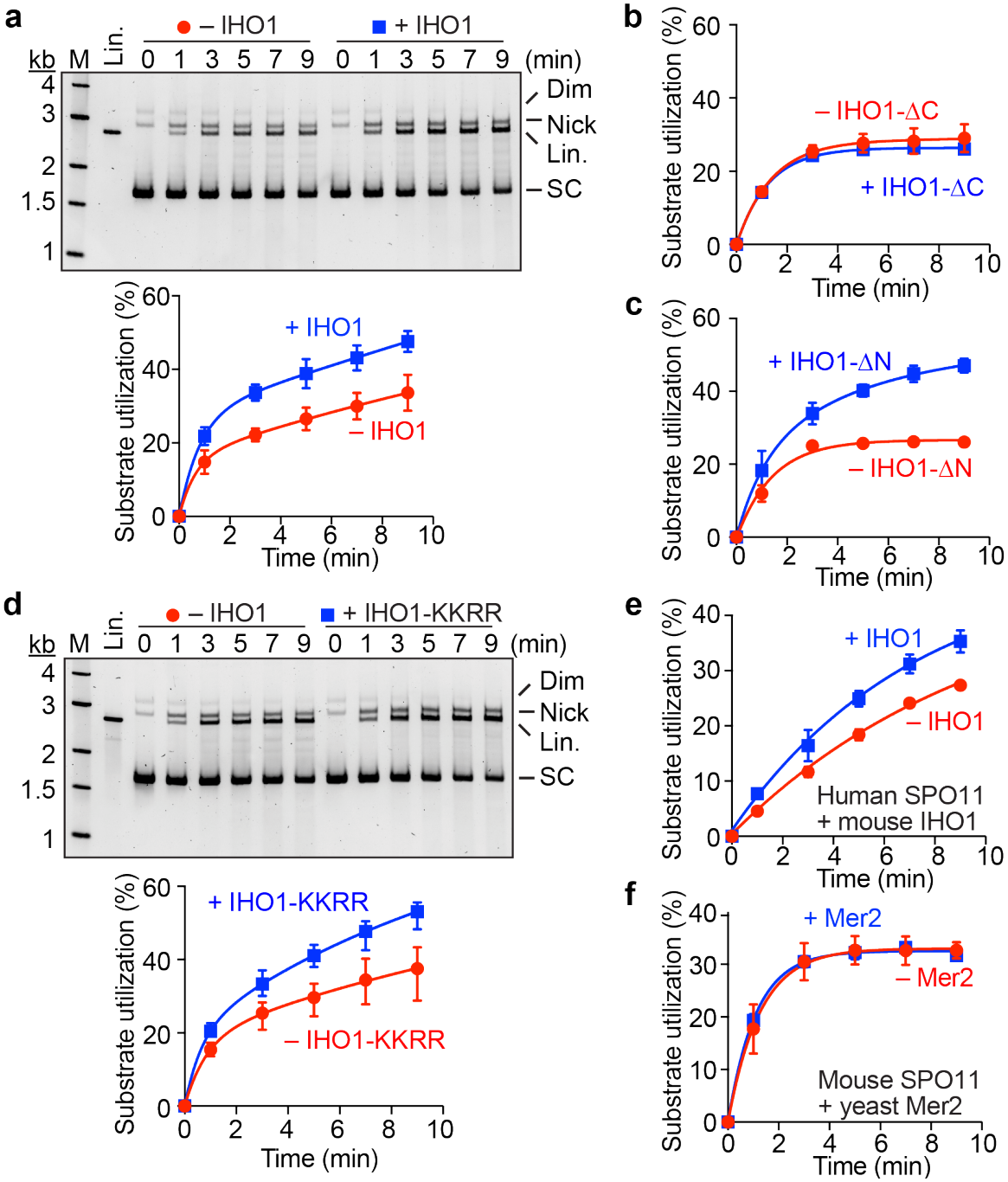
Stimulation of SPO11 DNA cleavage by IHO1. In all panels, reactions contained 4 ng/µl pUC19 DNA, 60 nM SPO11–TOP6BL, and 5 mM MnCl_2_, with or without 37.5 nM IHO1 or Mer2. **a**, Stimulation of SPO11–TOP6BL by wild-type IHO1. A representative gel is shown above (deproteinized samples separated on an agarose gel stained with SYBR Gold), with migration positions of supercoiled (SC), linear (Lin.), nicked, and plasmid dimer (Dim) forms indicated. Quantification is shown below (n = 3 experiments); substrate utilization is the percentage of DNA molecules that were cut at least once, after subtraction of background from IHO1-only controls (**Extended Data Fig. 2b**). Error bars on cleavage time courses throughout this study represent mean ± s.d. when n ≥ 3 experiments and mean ± range when n = 2 experiments. If error bars are not visible, they are smaller than the plotted points. **b–d**, Loss or retention of DNA cleavage stimulation by mutant IHO1 proteins lacking the IHO1 C-terminal IDR (panel b), lacking the N-terminal IDR (panel c), or with a disrupted basic patch (panel d, KKRR_121–124_ mutated to AAAA) (n = 2 experiments for each mutant). Representative gels are shown in panel d and **Extended Data Fig. 2e,f**. **e,f**, Cross-species mixing experiments. Mouse IHO1 stimulates human SPO11–TOP6BL complexes (panel e), but yeast Mer2 does not stimulate mouse SPO11–TOP6BL (panel f) (n = 2 experiments in each panel). Purified proteins and representative DNA cleavage gels are shown in **Extended Data Fig. 2h,i**.

Under these conditions, inclusion of 37.5 nM IHO1 (tetramer concentration; roughly equimolar with dimeric SPO11–TOP6BL complexes) resulted in reproducible stimulation of DNA cleavage. On gels, accumulation of cleaved DNA was notably faster at early time points (1–3 min; **Fig. 2a**), and considerably more smeared signal from multiply-cut molecules was apparent at later time points (10–30 min; **Extended Data Fig. 2a**). Quantification indicated that the initial phase of the reaction displayed the biggest change: it was ∼1.3-fold faster and consumed ∼1.4-fold more of the substrate in the presence of IHO1 (note that quantification focuses on the first strand cleavage event (nick or DSB) and thus underestimates total strand breakage when multi-cutting becomes prominent). The slower second phase appeared to be similar with or without IHO1.

Weak DNA cleavage activity was detectable with IHO1 alone, presumably from a contaminating nuclease rather than an activity intrinsic to the protein (**Extended Data Fig. 2b**). To minimize this background, we focused subsequent experiments on early time points when cleavage in the IHO1-alone control is minimal, and we subtracted the IHO1-alone background to quantify the SPO11-specific signal.

IHO1 still stimulated the weaker SPO11–TOP6BL DNA cleavage activity when the presumably more physiological divalent metal Mg^2+^ was used in place of Mn^2+^ (**Extended Data Fig. 2c**) and on positively supercoiled substrates (**Extended Data Fig. 2d**). IHO1-ΔC showed no detectable stimulation of SPO11–TOP6BL, but IHO1-ΔN stimulated DNA cleavage at least as efficiently as full-length IHO1 (**Fig. 2b,c and Extended Data Fig. 2e,f**). Thus, there are determinants required for stimulation in the C-terminal ∼half of IHO1, whereas the N-terminal region including the REC114-interacting SSM1 is dispensable.

These results parallel the condensate formation data, in which IHO1-ΔC is also defective, but two observations suggest that large condensates are not the primary vehicle for stimulation. First, the IHO1-KKRR mutant stimulated SPO11 cleavage normally despite reduced condensation (**Fig. 2d**). Second, PEG inhibited both the basal SPO11–TOP6BL activity and the ability of IHO1 to stimulate DNA cleavage (**Extended Data Fig. 2g**). These observations suggest that large condensates per se are not required for stimulation in this minimal in vitro assay, and may even be counterproductive, perhaps by sequestering IHO1 and/or SPO11 into assemblies that are too large or stable to support productive dimer formation.

We also tested whether stimulation is evolutionarily conserved. Human SPO11–TOP6BL complexes were less active than mouse complexes under identical conditions, but mouse IHO1 stimulated their cleavage activity to a comparable degree, suggesting that the mechanism of stimulation is conserved in mammals (**Fig. 2e and Extended Data Fig. 2h**). In contrast, Mer2 did not detectably stimulate mouse SPO11–TOP6BL complexes (**Fig. 2f and Extended Data Fig. 2i**). This species specificity over larger evolutionary distance likely reflects the low sequence conservation between Mer2 and IHO1^33^. More importantly, the lack of stimulation by Mer2 rules out a potential trivial explanation for stimulation in which IHO1 condensates sequester DNA, thereby reducing the free DNA concentration and alleviating the substrate inhibition caused by the kinetic trap. Because Mer2 and IHO1 have similar DNA condensation activities but only IHO1 stimulates cleavage, this nonspecific sequestration model is effectively ruled out. Taken together, these cross-species tests suggest that stimulation requires specific, evolutionarily conserved interactions between IHO1 and SPO11–TOP6BL complexes.

### IHO1 fosters SPO11 dimerization

Because the most pronounced effect of IHO1 was to increase the rate and extent of the rapid initial phase of the cleavage reaction, which reflects the activity of the dimeric subpopulation of SPO11 complexes assembled on the DNA before the time course begins^6^, we hypothesized that IHO1 acts primarily by facilitating dimer formation. A key prediction of this hypothesis is that stimulation should be greater, in fold terms, under conditions that more strongly disfavor dimer formation. To test this, we reduced SPO11–TOP6BL concentration while holding DNA substrate constant, which increases the fraction of monomeric complexes bound to DNA and further limits dimer formation (**Fig. 3a and Extended Data Fig. 3a**).

**Fig. 3.**
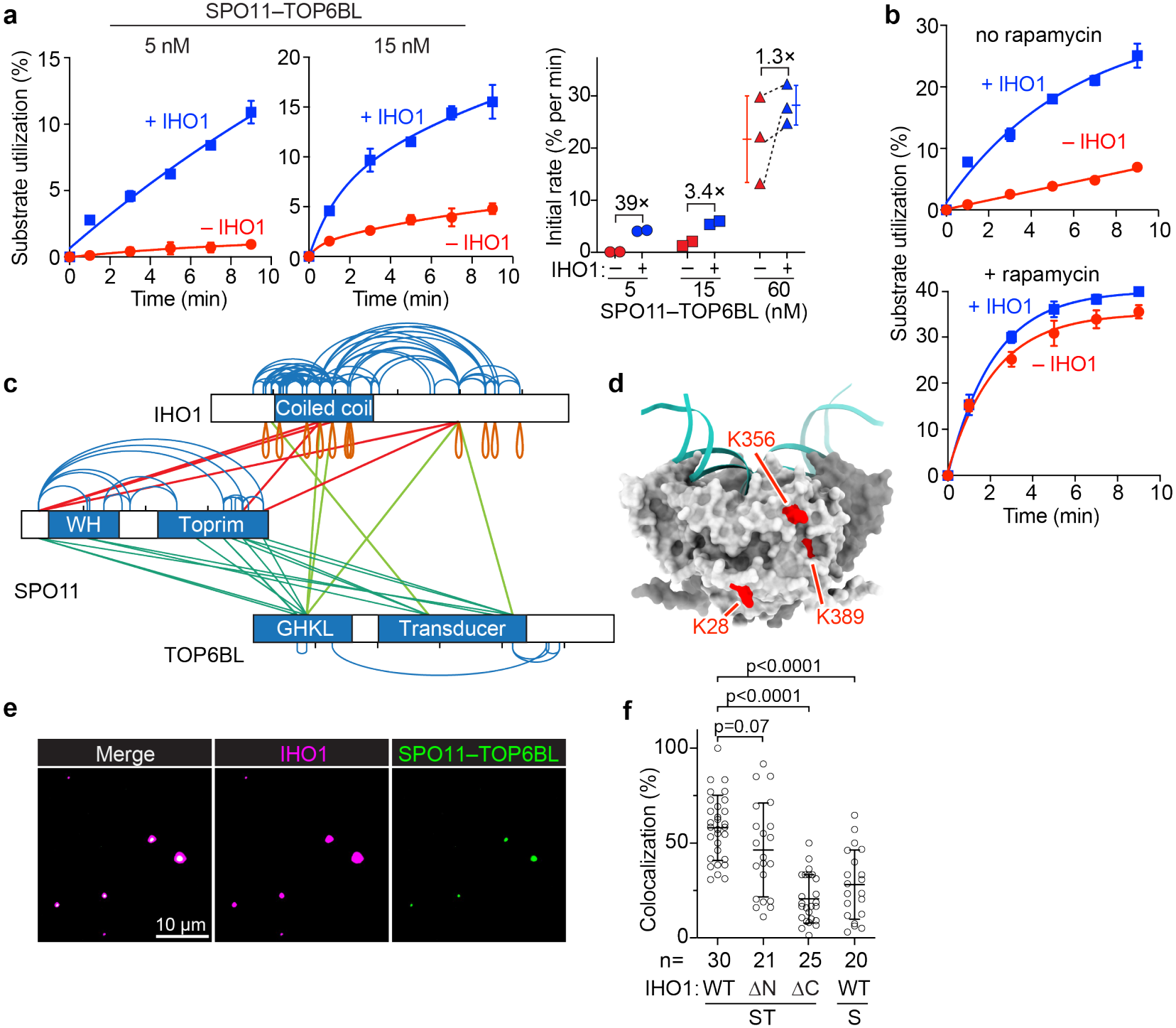
Stimulation of SPO11 dimerization and physical IHO1–SPO11–TOP6BL contacts. **a**, Increased IHO1 stimulation as greater DNA substrate excess weakens basal DNA cleavage activity. DNA remained at 4 ng/µl, but the SPO11–TOP6BL concentration was reduced to 15 or 5 nM. The graphs at left and center quantify DNA cleavage time courses (n = 2 experiments; representative gels in **Extended Data Fig. 3a**). The graph at right shows the initial rate of cleavage for individual time courses (including 60 nM SPO11–TOP6BL from **Fig. 2a**; n = 3 experiments, with lines connecting pairs of values for each experiment) and the average fold stimulation by IHO1. **b**, Attenuated IHO1 stimulation when SPO11 dimerization is artificially induced. Reactions contained 7.5 nM each of ^FKBP^SPO11–TOP6BL and ^FRB^SPO11–TOP6BL complexes with or without 5 µM rapamycin (n = 2 experiments). Representative gels are in **Extended Data Fig. 3b**. **c**, XL–MS of a mixture of IHO1 and SPO11–TOP6BL complexes in the absence of DNA. Arches and lines represent intrachain and interprotein crosslinks, respectively. Orange loops connect two copies of the same lysine residue, which must therefore represent intermolecular contacts. **d**, Positions of lysine residues in SPO11 (red) that crosslink to IHO1, displayed on a surface representation of an AlphaFold3 model of a SPO11 dimer bound to DNA^6^. **e,f**, Incorporation of SPO11–TOP6BL complexes into IHO1 nucleoprotein condensates. Panel e shows a representative epifluorescence microscope image containing mixed condensates of Alexa Fluor 594-labeled wild-type IHO1, Alexa Fluor 488-labeled SPO11–TOP6BL, and pUC19 DNA (not visualized) in the presence of 5% PEG 8000. Representative microscope images of IHO1 truncations and mixtures lacking TOP6BL are in **Extended Data Fig. 3e,g**. Panel f shows the fraction of IHO1 foci that contained SPO11 (S) or SPO11–TOP6BL (ST) signal. Each point is the colocalization percentage in one 129.24 × 129.24 µm microscope field (2,048 × 2,048 pixels). Error bars are means ± s.d. The number of fields (n) for each condition is indicated; p values are from two-tailed unpaired t-tests with Welch’s correction.

In the absence of IHO1, DNA cleavage activity decreased steeply with decreasing SPO11–TOP6BL concentration. The initial cleavage rate at 60 nM protein was 22% of the substrate consumed per min (**Fig. 2a and 3a**). This decreased to 1.7% per min at 15 nM (∼13-fold lower rate for a 4-fold reduction in protein), and cleavage was barely detectable at 5 nM (<0.1% per minute; >200-fold lower rate for a 12-fold reduction in protein) (**Fig. 3a**). This pronounced concentration dependence is consistent with a strong dimerization barrier under these conditions and matches expectations from prior substrate-inhibition analysis^6,8^.

Strikingly, stimulation by IHO1 increased substantially as SPO11–TOP6BL concentration decreased, going from 1.3-fold stimulation of the initial cleavage rate at 60 nM SPO11–TOP6BL to 3.4-fold at 15 nM and ∼40-fold at 5 nM (**Fig. 3a**). This inverse relationship between the basal cleavage rate and the magnitude of IHO1 stimulation matches our prediction.

A converse prediction is that IHO1 stimulation should be diminished when dimerization is already rendered efficient by other means. We previously showed that fusion of SPO11 to artificial dimerization domains FKBP and FRB, which heterodimerize in the presence of rapamycin^36^, greatly increases DNA cleavage efficiency^6^. We reasoned that these fusion proteins should be relatively insensitive to IHO1 stimulation in the presence of rapamycin but not its absence.

Without rapamycin, a 1:1 mixture of the FKBP- and FRB-SPO11 fusions (15 nM total SPO11–TOP6BL complexes) showed cleavage activity comparable to unfused core complexes at the same concentration (∼0.9% per min initial rate; **Fig. 3b and Extended Data Fig. 3b**). Addition of rapamycin increased the initial cleavage rate by ∼17-fold (∼15% per min), consistent with rapamycin-dependent tethering increasing the fraction of cleavage-competent dimers, as previously observed^6^. IHO1 strongly stimulated activity of the fusion proteins in the absence of rapamycin (∼9.5-fold), showing that the fusion domains do not prevent IHO1 from acting (**Fig. 3b**). However, when rapamycin was included, IHO1 provided only minimal additional benefit (∼1.2-fold further stimulation). This near-complete suppression of IHO1 activity when dimerization is artificially induced is as predicted if IHO1 works predominantly by promoting dimer formation. The small residual stimulation in the presence of rapamycin likely reflects that not all fusion proteins are dimerized at equilibrium^6^. If so, the fact that stimulation in the presence of rapamycin is only minimal further implies that IHO1 does not stimulate the intrinsic rate of cleavage by existing dimers, although we cannot exclude a quantitatively modest contribution.

Stimulation by IHO1 had little, if any, effect on the pronounced rotationally symmetric base-composition preference that SPO11–TOP6BL complexes display at cleavage sites in vitro, with G favored at position −3 (relative to the dyad axis), C at +3, and AT in the center^6,8^ (**Extended Data Fig. 3c**). This finding suggests that IHO1 does not substantially alter the fine-scale catalytic properties of the cleavage reaction, lending further support to the inference that stimulation arises primarily or exclusively via facilitated dimerization.

### Physical contacts between IHO1 and SPO11–TOP6BL

No stable, stoichiometric assemblies of IHO1/Mer2 with SPO11 core complexes have been reported by co-purification or pull-down approaches. To probe for weaker but specific interactions, we performed crosslinking followed by mass spectrometry (XL-MS) on mixtures of purified IHO1 and SPO11–TOP6BL in the absence of DNA (**Fig. 3c**). Because nucleoprotein condensates were not present, this approach interrogates protein–protein proximity independent of DNA-mediated co-assembly.

We detected extensive crosslinks within IHO1 itself, consistent with the high local density of lysines in the tetramer (**Fig. 3c**). Multiple crosslinks between identical lysines from two copies of the same residue (which must be intermolecular) were observed across the coiled-coil domain, and the inter-Cα distances for these lysines in the AlphaFold3 tetrameric models were within the expected range for the crosslinking agent (**Extended Data Fig. 3d**). Additional crosslinks in the C-terminal IDR (IDR-C) formed a distinct cluster spanning approximately residues 350–500. Several of these were intermolecular self-links, suggesting within-tetramer interactions, and several were between IDR-C and the coiled-coil region, suggesting that the protein may fold back on itself (**Fig. 3c**).

Crosslinks were less numerous within SPO11–TOP6BL and no homotypic lysine self-links were detected for SPO11 or TOP6BL, consistent with a monomeric 1:1 complex as the basal and most abundant unit in solution (**Fig. 3c**). Prominent crosslinks were observed between the SPO11 winged-helix (WH) domain and the TOP6BL transducer domain, consistent with structural models. Additional crosslinks connected the TOP6BL GHKL and transducer domains to the SPO11 Toprim domain.

Most importantly, we detected crosslinks of two regions within IHO1 (mid-coiled-coil domain and around residue 400 in IDR-C) with both SPO11 and TOP6BL (**Fig. 3c**). The involved SPO11 residues map to two positions in the Toprim domain and one position in an N-terminal alpha helix that extends from the WH domain and wraps around the Toprim domain (described further below). Notably, these three SPO11 residues cluster on one face of the protein that is distinct from the SPO11–SPO11 interface predicted in dimer models (**Fig. 3d**). If IHO1 binds SPO11 at this surface, it would therefore be sterically compatible with SPO11 dimerization. The TOP6BL residues that crosslinked to IHO1 include positions in the middle of the GHKL domain and two sites within the transducer domain. Importantly, the sites on SPO11 and TOP6BL that crosslink to IHO1 also crosslink to each other (**Fig. 3c**). These crosslinks thus define a coherent network of proximity relationships between IHO1 and both subunits of the core complex in the absence of DNA.

We did not detect crosslinks that would be unambiguously diagnostic of stable dimerization of SPO11–TOP6BL complexes under these conditions. This absence may reflect that even in the presence of IHO1, dimerization is transient or low in steady-state abundance, or alternatively that IHO1 promotes dimerization preferentially in the context of DNA binding.

### Recruitment of SPO11 into IHO1 condensates

As an orthogonal test for interactions, we asked whether IHO1 condensates can incorporate SPO11–TOP6BL, similar to yeast Mer2^34^. We mixed fluorescently labeled SPO11–TOP6BL and IHO1 with DNA and imaged the resulting assemblies by epifluorescence microscopy (**Fig. 3e**). Colocalization was readily observed, with ∼60% of IHO1 foci containing detectable SPO11–TOP6BL signal (**Fig. 3f**), and 100% of SPO11–TOP6BL foci associating with IHO1 condensates (n = 239 SPO11–TOP6BL foci). Deleting the IHO1 N-terminal region had little effect on colocalization, but the residual condensates formed with the IHO1-ΔC truncation were less likely to recruit SPO11–TOP6BL (**Fig. 3f and Extended Data Fig. 3e**). When purified SPO11 alone (**Extended Data Fig. 3f**) was used, fewer IHO1 condensates were positive for SPO11 (**Fig. 3f and Extended Data Fig. 3g**), suggesting that TOP6BL stabilizes interactions with IHO1.

### TOP6BL is required for stimulation by IHO1

SPO11 alone is competent to cleave DNA in vitro^8^, so we asked whether TOP6BL is needed for stimulation by IHO1. Because of difficulties in purifying FLAG-SPO11 on its own, we added an MBP tag to improve yield. This tag does not appear to affect DNA cleavage activity for SPO11–TOP6BL complexes on negatively supercoiled plasmid substrates (**Extended Data Fig. 3h**) but does slightly reduce cleavage rate on short oligonucleotide substrates (see below), so side-by-side comparisons of MBP-SPO11 with MBP-SPO11–TOP6BL were performed for most experiments.

Under our standard assay conditions, SPO11 alone cut plasmid DNA robustly, as expected (**Fig. 4a**). However, this cleavage activity was not stimulated by IHO1. At 60 nM SPO11, at best a marginal increase in cleavage was observed that was within the variability of the assay. At 15 nM, SPO11 alone showed only weak activity that could not be stimulated by IHO1 to rise above the IHO1-alone background (**Fig. 4a and Extended Data Fig. 4a**). Thus, stimulation by IHO1 is negligible or extremely weak in the absence of TOP6BL. Parenthetically, this result further rules out the trivial substrate sequestration hypothesis: if IHO1 acted solely by reducing the free DNA concentration, it should stimulate SPO11 alone as effectively as SPO11–TOP6BL.

**Fig. 4.**
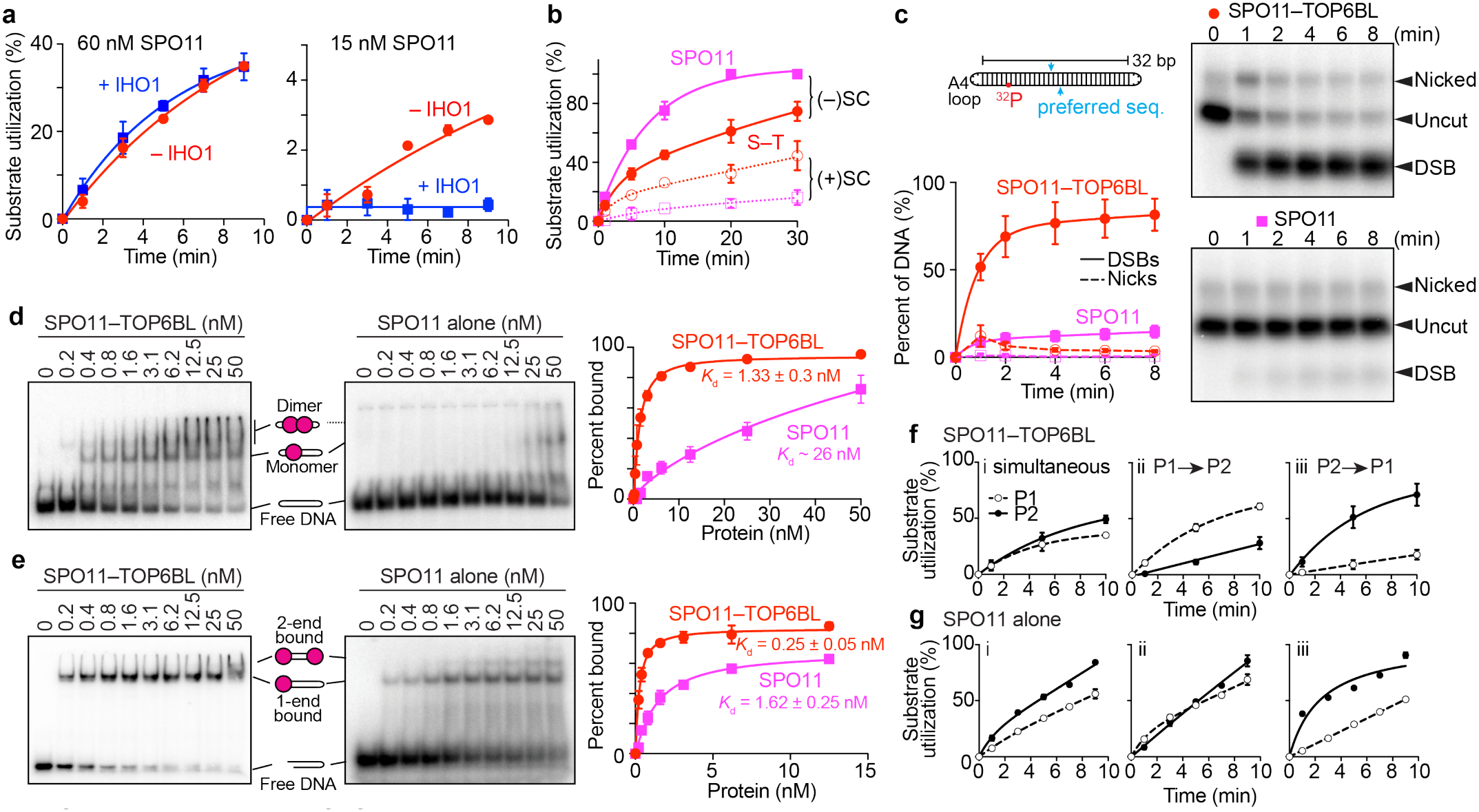
TOP6BL contributions to SPO11 activity. **a**, TOP6BL is required for stimulation by IHO1. Background-subtracted quantification is shown for DNA-cleavage time courses conducted with the indicated concentrations of MBP-SPO11 alone, with or without 37.5 nM IHO1 (n = 2 experiments per condition). Representative gels are in **Extended Data Fig. 4a. b**, Comparison of DNA cleavage by 100 nM MBP-SPO11–TOP6BL (S–T) or MBP-SPO11 alone on negatively or positively supercoiled plasmid substrates [(–)SC or (+)SC, respectively, n = 2 experiments per condition]. Representative gels are in **Extended Data Fig. 4b**. **c**, Comparison of DNA cleavage by 10 nM MBP-SPO11–TOP6BL (n = 3 experiments) or MBP-SPO11 alone (n = 2) on a short oligonucleotide substrate. **d,e**, Comparison of DNA binding by MBP-SPO11–TOP6BL (n = 3 experiments) or MBP-SPO11 alone (n = 2) internally to the oligonucleotide cleavage substrate (panel d) or to the two-nucleotide 5’-overhang end of a hairpin substrate (panel e). Apparent *K*_d_ values (± s.e.) are shown. **f,g**, TOP6BL enhances commitment to a pre-bound DNA substrate. SPO11–TOP6BL complexes or MBP-SPO11 alone (panels f and g, respectively; 100 nM protein; n = 2 experiments per condition) were incubated with 4 ng/µl each of pUC19 (P1, 2.7 kb) and plasmid mp134 (P2, 6.8 kb). Protein was mixed with both plasmids on ice before initiating cleavage reactions by transfer to 37 °C (i. simultaneous) or was incubated with one plasmid on ice and the second plasmid was added immediately before transfer to 37 °C (ii. P1®P2 and iii. P2®P1). Data in panel f are reproduced from ref.^6^. A representative gel for panel g is in **Extended Data Fig. 4d**.

### TOP6BL enforces kinetic trapping by increasing SPO11 DNA-binding affinity

We further sought to understand what additional biochemical roles TOP6BL plays independent of IHO1 by comparing properties of SPO11 alone with SPO11–TOP6BL. On negatively supercoiled DNA, SPO11 alone was modestly more active than SPO11–TOP6BL (∼1.6-fold higher initial rate; **Fig. 4b and Extended Data Fig. 4b**). Altering the substrate topology, however, reversed these relative activities. Whereas SPO11–TOP6BL showed only a modest activity decrease (∼42%) on positively supercoiled substrates^6^, SPO11 alone was ∼9-fold less active on positively than negatively supercoiled DNA (**Fig. 4b**). Consequently, SPO11 alone was ∼3-fold less active than SPO11–TOP6BL on positively supercoiled DNA.

This difference was even starker on a short duplex oligonucleotide that we optimized relative to a prior substrate^6^ by making the DNA shorter and including a better match to the preferred cleavage sequence (**Extended Data Fig. 4c**). Under conditions that essentially saturate this substrate with SPO11–TOP6BL dimers, the DNA was cleaved rapidly to near completion (>70% DSBs and ∼5% nicks within 2–3 min; **Fig. 4c**). In contrast, SPO11 alone produced only ∼10% cleavage by 2 min, with little additional increase at later time points (**Fig. 4c**).

These catalytic differences were accompanied by marked differences in DNA binding affinity. For internal binding to the oligonucleotide cleavage substrate, SPO11–TOP6BL bound with an apparent Kd of ∼1.3 nM and exhibited substantial amounts of supershifted material, likely reflecting dimerization on DNA (**Fig. 4d**). In contrast, SPO11 alone bound to this substrate much more weakly (Kd ∼26 nM) and showed little or no detectable supershift at 50 nM protein, indicating weak ability to dimerize (**Fig. 4d**). For the higher affinity end binding to a hairpin substrate with a 2-nt 5′ overhang^6^, SPO11–TOP6BL bound with sub-nanomolar affinity (apparent Kd ∼0.25 nM), whereas SPO11 alone bound with ∼6–7-fold lower affinity (K_d_ ∼1.6 nM) (**Fig. 4e**), consistent with prior results^8^. The substantially lower DNA-binding affinity of SPO11 alone explains why it cleaves the oligonucleotide substrate poorly, but it creates a paradox: if SPO11 binds DNA weakly, why is it more active than SPO11–TOP6BL on negatively supercoiled plasmids? The kinetic trapping in SPO11–TOP6BL reactions provides a potential answer. If SPO11 has a higher off rate, it should exchange between DNA sites more readily and thus make more numerous productive dimer configurations over time, netting more efficient cleavage.

To test this idea, we performed substrate competition experiments in which SPO11 was pre-bound to plasmid DNA on ice, then challenged with a second plasmid of different size prior to initiating cleavage at 37 °C. For SPO11–TOP6BL complexes, we previously showed^6^ that mixing the proteins with both plasmids simultaneously resulted in similar initial cleavage rates for both substrates (with greater eventual cutting of the larger plasmid, consistent with its larger target size) (**Fig. 4f**). In sequential addition, the pre-bound plasmid was cleaved rapidly, while the challenge plasmid was cleaved more slowly with kinetics resembling the slow second phase, reflecting high-affinity trapping of SPO11–TOP6BL complexes on the first DNA.

SPO11 alone behaved differently (**Fig. 4g and Extended Data Fig. 4d**). While the pre-bound substrate still retained an advantage over the challenge substrate at early time points, the challenge plasmid was less disadvantaged than in reactions with SPO11–TOP6BL. In particular, when the larger plasmid was presented as the challenge, it showed only a modest initial disadvantage, and by 5–10 min was cut to an equal or greater extent than the smaller, pre-bound plasmid. This behavior is consistent with faster exchange and reduced kinetic trapping for SPO11 alone due to its lower DNA binding affinity.

### Cryo-EM structures of SPO11–TOP6BL–DNA complexes

To understand SPO11–TOP6BL architecture and the structural basis of its interaction with DNA, we derived cryo-EM structures of the protein bound to a 23-bp duplex hairpin DNA substrate with a two-nucleotide

5¢ overhang on one end. Two final density maps were obtained at resolutions of 3.2 Å and 5.9 Å (**Extended Data Fig. 5**). The 3.2 Å map allowed us to build nearly all sidechains of SPO11 and many within the TOP6BL transducer domain (residues 365–450). Only the backbone could be modeled for several regions of the TOP6BL transducer (residues 196–205, 222–307, 321–333 and 347–364) and GHKL domains (124–137), reflecting their flexibility relative to SPO11. The 5.9 Å map enabled docking of only the main chain into the density, with tracing guided by the 3.2 Å structure. For analysis of protein-protein and protein-DNA interactions, we relied primarily on the higher-resolution map. A single copy of the SPO11–TOP6BL complex adopts a V-shaped architecture with the DNA overhang end buried in the cleft between the WH and Toprim domains (**Fig. 5a–c**) (**Movie 1**). SPO11 makes extensive contacts with DNA through both domains, but there are no clear interactions between TOP6BL and DNA (**Fig. 5c**). The SPO11 WH domain and TOP6BL transducer domain interact via two pairs of helices that assemble a four-helix bundle (**Extended Data Fig. 6a–c**), consistent with AlphaFold3 models^6,8^. We observed strong density assigned to a Mg^2+^ ion close to Toprim active site residues E224, D277 and D279 (**Fig. 5a,d**).

**Fig. 5.**
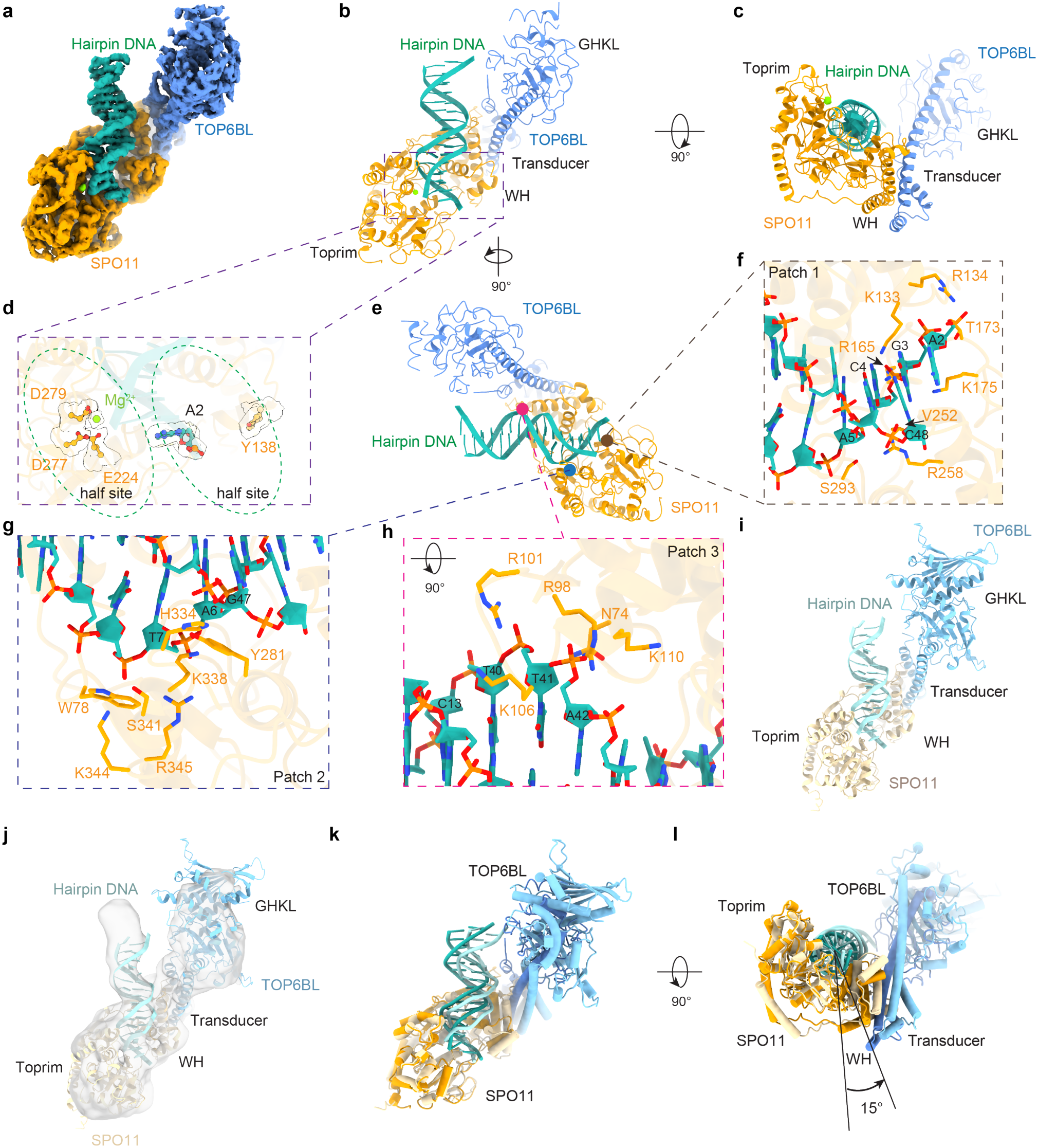
Cryo-EM structures of the SPO11–TOP6BL complex bound to a DNA end. **a**, Cryo-EM density map of SPO11–TOP6BL bound to hairpin DNA. Density corresponding to SPO11, TOP6BL, and DNA is colored orange, blue and teal, respectively. **b**, Atomic model of state I of the SPO11–TOP6BL–DNA complex. Domain organization of SPO11 (Toprim and WH domains) and TOP6BL (GHKL and transducer domains) is indicated. **c**, A view rotated 90° as compared to **b**, highlighting the overall architecture and positioning of the hairpin DNA within the central channel. **d**, Close-up view of SPO11 active site residues showing coordination of Mg^2+^ by the metal-binding Toprim residues (D277, D279 and E224) engaged with the 3’-OH end, and the catalytic tyrosine (Y138) on the opposite side of the duplex. Two half cleavage sites are highlighted with dashed green circles. Density is shown for nucleotide A2 of the 5’ overhang; the 5’-most nucleotide (T1) is not visible in the density map. **e**, Overview of the DNA-binding interface, with dots indicating regions representing three major DNA-contact patches. **f**, Close-up of Patch 1, showing SPO11 residues engaging the DNA backbone and bases of the 5’ overhang and adjacent duplex segment. **g**, Close-up of Patch 2, highlighting interactions between SPO11 residues and the DNA duplex. **h**, Close-up of Patch 3, showing additional SPO11–DNA contacts. **i**, Atomic model of state II of the SPO11–TOP6BL–DNA complex. SPO11 is shown in wheat, TOP6BL in light blue and hairpin DNA in light cyan. **j**, Cryo-EM density map corresponding to state II, with the fitted atomic model shown as ribbons. **k**, Superposition of states I and II. The color scheme is the same as in **Figs. 5b** and **5i**, with alignment based on the SPO11 Toprim domain. **l**, A view rotated 90° of **k**, illustrating a ∼15° rotation between states I and II in the SPO11 WH domain.

These residues are positioned near the 3¢ strand terminus with E224 contacting the terminal 3¢-OH, which likely explains the strong selectivity for binding to a recessed 3¢ end. The catalytic residue Y138 is located far from this metal-binding pocket (**Fig. 5d**), as expected for a single SPO11 polypeptide containing separate catalytic half sites (**Extended Data Fig. 1a**).

Of the two-nucleotide T1-A2 5¢ overhang, density was only clearly visible for residue A2 interacting with the WH domain of SPO11 (**Fig. 5d**). Terminal nucleotide T1 cannot be modeled, presumably due to flexibility. The mouse protein structure appears to represent a monomeric, product-bound complex consistent with yeast cryo-EM structures^15^. Of note, residue Y138, which would be covalently attached to the 5¢ phosphate of T1 in a true product complex, is positioned 11 Å away from the DNA backbone (relative to A2) (**Fig. 5d**). This suggests that the single-stranded DNA of the overhang in a post-cleavage complex deviates substantially from the path it would take in B-form DNA, consistent with AlphaFold3 prediction of sharp bending and unwinding of this part of the DNA duplex in the pre-DSB configuration^6,8^.

### SPO11–DNA interactions

SPO11 forms a left-handed wrap around the DNA, with the alignment stabilized by multiple protein-DNA contacts that can be grouped into three distinct patches (**Fig. 5e–h and Extended Data Fig. 6d**). The first patch, comprising a cluster of mostly basic residues from both WH and Toprim domains, embraces the DNA backbone of the 5¢-terminal strand making multiple contacts with the G3-C4-A5 triplet (**Fig. 5e,f**). Specifically, at the first duplex nucleotide (G3), R134 and T173 both hydrogen bond to the 5¢ phosphate and K175 appears to contact the guanine base; at C4, the phosphate is bound in a bifurcated interaction with K133 and R165; and at A5, the phosphate contacts both R258 and S293 (**Fig. 5f**). Additionally, immediately adjacent to this patch, the main chain of V252 makes a minor-groove-specific contact with the outermost G3•C48 base pair.

The second patch, mostly within the Toprim domain, bridges across the minor groove starting near the metal-binding pocket (**Fig. 5e,g and Extended Data Fig. 6d**). On the 3¢-terminal strand, H334 engages in a lone-pair–π interaction with the DNA backbone, where the face of the imidazole ring packs against a non-bridging phosphate oxygen of G47 at a distance of 3.0 Å. On the opposite strand, the phosphate of T7 forms a canonical hydrogen bond with S341 and potential weaker, long-range hydrogen bonds with the indole nitrogen of W78 (3.6 Å) and the e-amino group of K344 (3.7 Å). R345 is positioned between the A6 and T7 phosphates, with the measured atomic distances (4.4 and 4.6 Å) suggesting interactions primarily mediated through long-range coulombic forces. In between the strands, Y281 and K338 insert into the minor groove, with Y281 establishing a sugar-π interaction with the deoxyribose of G47 (**Fig. 5g**).

The third patch is a cluster of mostly basic residues in the WH domain (N74, R98, R101, K106, and K110) that form a positively charged pocket that anchors the DNA backbone of the 3¢-terminal strand at T40-T41-A42 (**Fig. 5e,h and Extended Data Fig. 6d**). K106 inserts into the minor groove and may also interact with the backbone of the opposite strand at the C13 phosphate. This patch’s interactions locate to the –10 region (numbering relative to the dyad axis of the cleavage site) and may thus explain the observed base composition bias at this position for SPO11 cleavage^6^.

Collectively, these three patches establish a stable triangular scaffold that captures the DNA and organizes the WH and Toprim domains. Many but not all of the involved residues were predicted by an earlier AlphaFold3 model^6^, but in most cases the empirical structure revealed DNA contact positions shifted by one or more nucleotides from the AlphaFold3 prediction, and a predicted contact between H450 of TOP6BL and the DNA was not observed (**Extended Data Fig. 6e and Supplemental Discussion**). Most DNA contacts involve the sugar-phosphate backbone or nonspecific insertion into the minor groove, resembling in broad strokes the yeast protein–DNA complex^6,15^ (**Extended Data Fig. 6f**), but with key differences addressed in more detail below.

### Two states of SPO11–TOP6BL–DNA complex

During data processing, we identified an alternative conformation of SPO11–TOP6BL–DNA complex, referred to hereafter as state II (with the higher-resolution structure designated as state I). Although state II was resolved at low resolution, we were able to dock into the density the main chain of SPO11 in its entirety, the transducer domain of TOP6BL, and the DNA (**Fig. 5i,j**). The GHKL domain of TOP6BL could not be well fitted into the map, consistent with its flexibility as observed in state I (**Fig. 5a,j**). To compare the two conformations, we aligned them using the Toprim domain as a reference. Relative to state I (shown in orange), the WH domain in state II (shown in wheat) shifts outward from the Toprim domain (**Fig. 5k**), as it undergoes an approximately 15° rotation (**Fig. 5l**) (**Movie 2**). Interestingly, state I more closely resembles the AlphaFold3 models^6^(**Extended Data Fig. 7a**), whereas state II is more similar to the yeast cryo-EM structure^15^(**Extended Data Fig. 7b**). Both states exhibit a different configuration of the WH domain relative to the Toprim domain when compared to the Topo VI holoenzyme (**Extended Data Fig. 7c,d)**.

### Evolutionary innovation in the architecture of SPO11 complexes

The cryo-EM structures demonstrate features that differ substantially between the yeast and mouse proteins. First, the yeast complex extends further along the DNA, contacting three base pairs further from the DNA end (**Extended Data Fig. 6f**). This larger footprint explains why short duplex DNA substrates can more readily accommodate two mouse SPO11–TOP6BL complexes binding simultaneously to both DNA ends, as compared to yeast core complexes^6,37^, in turn accounting for mouse allowing DSBs to be in closer proximity on the same chromatid in vivo^38,39^. Second, the “wing” in the WH domain comprises a loop anchored by antiparallel beta strands in both species, but the sequence and function of the wings differ substantially (**Extended Data Fig. 8a,b**). In mouse, N74 and R101 in the anchoring beta sheet contact the DNA (**Extended Data Fig. 6d**), but the structurally equivalent residues in yeast (N73 and D90, respectively) do not. In yeast, the segment between these strands includes a stretch of four lysines (residues 74–77) previously inferred to be near the DNA based on hydroxyl radical protein cleavage^15,16^ (**Extended Data Fig. 6f**), but most of the segment (76–85) was disordered in cryo-EM structures^15^ (**Extended Data Fig. 8b**). In mouse, the insertion segment is larger (22 residues instead of 12) and structured, with a second pair of antiparallel beta strands (**Extended Data Fig. 8a,b**). The folded back tip of the mouse insertion approaches the Toprim domain (similar to archaeal Top6A^40^) and thus may provide a different constraint from yeast for the relative positions of the WH and Toprim domains (**Extended Data Fig. 8c**). Furthermore, after the loop-anchoring beta sheet, the mouse protein chain makes a sharp turn to go into the next alpha helix of the WH domain, but the yeast protein has a longer insertion loop (13 residues to mouse’s 5) that approaches the DNA and includes an H101 “finger” that inserts into the minor groove (**Extended Data Fig. 6f and Extended Data Fig. 8a,b**). The yeast loop would clash with the DNA if the duplex were in the same position as in the mouse structure, thus explaining in part the conformational differences between the species for the DNA-bound complexes. Interestingly, the mouse SPO11 wing structure more closely resembles that of the archaeal Top6A protein^40^, suggesting that yeast Spo11 has diverged substantially from the ancestral protein.

Third, the disposition of the SPO11 N-terminal helix differs between the species. In yeast, this helix directly contacts Rec102 and Rec104^15^, but in mouse, it folds back in the opposite direction and instead packs against the Toprim domain (**Extended Data Fig. 8d**), where it may contribute to interactions with IHO1 (**Fig. 3d**). The N-terminal helix thus exemplifies evolutionary plasticity in both within-protein and between-protein contacts that may fine-tune behavior of the DSB machinery.

## Discussion

IHO1 counteracts SPO11’s kinetic trap by stimulating dimerization, likely via direct protein-protein interactions. The biochemical similarities between IHO1 and yeast Mer2^23,32,34^ suggest that this IHO1 function is conserved despite the poor sequence identity. In our minimal in vitro system, formation of large IHO1 condensates is separable from stimulation: the KKRR mutant has full stimulatory activity despite reduced condensation, and PEG enhances condensation while inhibiting stimulation. Moreover, IHO1 crosslinked with SPO11–TOP6BL complexes in the absence of DNA and therefore of condensates. We hypothesize that interactions responsible for stimulation in our reconstituted system operate at the level of individual IHO1 tetramers or small assemblies. Non-exclusive possibilities for the mechanism of stimulation include pairs of IHO1 tetramers bracing SPO11–TOP6BL dimers on DNA, stabilized by IHO1–DNA or tetramer–tetramer interactions (**Extended Data Fig. 8e**), or IHO1 stabilizing a dimer-competent conformation of the SPO11 WH and Toprim domains.

Our studies reveal two new roles for TOP6BL: it enhances DNA binding by SPO11 and thereby enforces kinetic trapping under substrate-inhibition conditions, and it is required for IHO1-dependent stimulation. The mechanism of the first role is currently unclear because we found no DNA-binding interface for TOP6BL in our structures, in contrast to the interactions for yeast Rec102 and Rec104^15^. One possibility is that TOP6BL stabilizes a SPO11 conformation that is favorable for DNA binding, but we do not exclude direct TOP6BL–DNA contacts involving portions of the protein that were not resolved in our structures.

The second role connects to a conserved function of the Top6B-like subunit in recruiting SPO11 to assemblies of its other accessory proteins. In yeast, Rec114 directly contacts the TOP6BL ortholog Rec102 and this interaction is critical for efficient recruitment of Spo11 core complexes into Rec114–Mei4–Mer2 condensates and for DSB formation in vivo^34^. In mice, binding of a C-terminal TOP6BL peptide to the REC114 pleckstrin-homology domain^41^ represents one mode by which TOP6BL serves as a scaffold for the wider accessory protein network. IHO1-mediated stimulation, as defined here, represents a second mode via a distinct contact surface.

The push-pull logic of TOP6BL enforcing the kinetic trap while IHO1 provides the means to escape it may be a general organizing principle ensuring that DSB formation occurs only when and where the appropriate molecular context has been established. We envision that condensate formation becomes important in this physiological context in vivo, perhaps for localizing activity to the correct chromosomal positions, achieving the concentrations needed for stimulation, and integrating inputs from the wider network of accessory proteins^5,29,42^.

## Materials and Methods

### Plasmid construction

Throughout this paper, FLAG-tagged SPO11 (without MBP tag) was used unless specified otherwise. The plasmids encoding FLAG-tagged mouse SPO11, FKBP-SPO11, FRB-SPO11 and untagged TOP6BL were adapted from previously reported constructs^6^, and the Mer2 construct was described previously^34^, which contains an N-terminus 6 × His-SUMO tag. For the FLAG-MBP-SPO11 construct, the MBP tag (derived from a yeast Rec102 expression construct^16^) was inserted into the FLAG-tagged SPO11 plasmid. For full-length mouse IHO1, the coding sequence (Uniprot: Q6PDM4) was codon optimized and synthesized by Integrated DNA Technologies (IDT). The sequence was cloned into the same vector used for the FLAG-MBP-SPO11 construct, and the FLAG tag was moved to the C terminus of IHO1 to generate the MBP-IHO1-FLAG construct. The IHO1 mutants (KKRR residues 121–124 mutated to AAAA; IHO1-ΔN: residues 106–574; IHO1-ΔC: residues 1–270) was generated using Q5 site-directed mutagenesis kit (New England Biolabs). For human SPO11 (Uniprot: Q9Y5K1-1) and its partner TOP6BL (Uniprot: Q8N6T0-1), the coding sequences were also optimized and cloned into the same backbone vector used for FLAG-MBP-tagged mouse SPO11 and untagged mouse TOP6BL, respectively.

### Protein expression and purification

Except Mer2 protein, all proteins were expressed in mammalian cells as previously described^6^, with minor modifications. Briefly, Expi293F™ cells (Gibco) were cultured in Expi293™ expression medium (Gibco) under 8% CO_2_ at 37 °C in a Multitron-Pro shaker (Infors) set to 125 rpm. Transfection or co-transfection was carried out when the cell density reached 3.0 × 10^6^ cells/ml. Prior to transfection, plasmids and linear polyethylenimine (PEI; Polysciences) were separately pre-incubated with 20 ml of expression medium for 5 min. The PEI and plasmid mixtures were then combined and incubated together 20 minutes before being added to the cells. Approximately 20 hr post-transfection, sodium butyrate was added to a final concentration of 10 mM. The cells were then cultured for an additional 72 hr (for a total of 4 days transfection) before harvesting.

For FLAG-tagged protein purification, cells were harvested and then lysed by sonication in buffer A (25 mM HEPES-NaOH, pH 7.5, 500 mM KCl) supplemented with 1 mM phenylmethylsulfonyl fluoride (PMSF), 1× Halt™ Protease Inhibitor Cocktail (Thermo Scientific) and 1 mM Tris-(2-carboxyethyl)phosphine (TCEP; Sigma). Following sonication, the lysate was clarified by centrifugation at 46,000 × g for 60 min. The resulting supernatant was incubated with anti-FLAG M2 affinity gel (Sigma A2220) for 2 hr at 4 °C, followed by gravity flow-through. Unless otherwise specified, all subsequent purification buffers included 1 mM dithiothreitol (DTT). The resin was washed in three rounds of sequential steps: first, with 50 ml of buffer A; second, 30 min incubation with buffer A containing 10 mM MgCl_2_ and 10 mM ATP to remove bound chaperone proteins; and third, with another 50 ml of buffer A. Bound proteins were eluted using buffer A containing 200 **µ**g/ml FLAG peptide (Invitrogen) and subsequently concentrated to ∼500 **µ**l using 30-kDa cut-off centrifugal filters (Millipore). The concentrated eluate was subjected to SEC using a Superdex 200 or Superose 6 Increase 10/300 GL column (GE Healthcare) on a UNICORN 7.6 system (version Build 7.6.0.1306). Peak fractions were analyzed by SDS-PAGE, and the targeted protein-containing fractions were pooled and further concentrated. Final aliquots were snap-frozen in liquid nitrogen and stored at –80 °C.

For MBP-FLAG tandem affinity purification, an additional amylose affinity chromatography was performed prior to anti-FLAG purification. In brief, the supernatant after centrifugation was first incubated with amylose resin (NEB) for 1 hr at 4 °C. The resin was then rinsed with 100 ml of buffer A, then proteins were eluted with buffer A containing 20 mM maltose and 1 mM EDTA after a 10-min incubation. The eluate was subsequently incubated with FLAG beads, and the remaining purification steps were carried out as described for FLAG-tagged proteins.

Mer2 plasmids were transformed into *E. coli* BL21(DE3) cells. Cells were grown at 37 °C until reaching an OD_600_ of approximately 0.6, after which protein expression was induced with 0.3 mM IPTG at 16 °C for 18 h. Cells were harvested and resuspended in lysis buffer (20 mM Tris-HCl, pH 7.5, 500 mM NaCl, 10% glycerol, 0.01 % Triton-X100, 40 mM imidazole, 1 mM PMSF, 2 mM 2-mercaptoethanol and 1× Halt™ Protease Inhibitor Cocktail). Cells were lysed by sonication and clarified by centrifugation at 46,000 × g for 60 min. The supernatant was loaded onto HisPur™ Ni-NTA Resin (Thermo Fisher) pre-equilibrated with 20 ml of lysis buffer. The lysate was incubated with the resin for 30 min, followed by rinsing with 50 ml of wash buffer (20 mM Tris-HCl, pH 7.5, 500 mM NaCl, 10% glycerol, 0.01 % Triton-X100, 40 mM imidazole). Bound protein was eluted with 20 ml of elution buffer (20 mM Tris-HCl, pH 7.5, 500 mM NaCl, 10% glycerol, 300 mM imidazole and 1 mM DTT). To remove the N-terminal 6 **×** His-SUMO tag, the eluate was incubated overnight with Ulp1 protease. The reaction mixture was then concentrated and diluted to reduce the salt concentration to 300 mM before being applied to a 5 ml HiTrap™ Heparin HP column (Cytiva). Two buffers were prepared for heparin chromatography: buffer B (20 mM Tris-HCl, pH 7.5, 10% glycerol and 1 mM DTT) and buffer C (20 mM Tris-HCl, pH 7.5, 10% glycerol, 1 M NaCl and 1 mM DTT). After protein binding, the column was washed with buffer B and 10% of buffer C to a final salt concentration of 100 mM, followed by elution with a linear gradient of buffer C. Peak fractions were pooled and concentrated to 500 µl, then chromatographed on a Superdex 75 column (GE Healthcare) equilibrated with gel filtration buffer (20 mM Tris-HCl, pH 7.5, 0.1% glycerol, 300 mM NaCl and 1 mM DTT). Peak fractions were collected and analyzed by SDS-PAGE. Purified Mer2 protein was concentrated and stored at –80 °C in small aliquots.

For fluorescent labeling, proteins were conjugated with Alexa Fluor 488 (Invitrogen no. A10235) or Alexa Fluor 594 (Invitrogen no. A10239), which contain tetrafluorophenyl and succinimidyl ester reactive groups, respectively, enabling covalent modification of primary amines. Labeling reactions were carried out for 1 h at room temperature. Following conjugation, proteins were purified by gel filtration. Fractions containing the labeled protein were pooled and concentrated using 30-kDa cutoff Amicon centrifugal filters (Millipore). Aliquots were flash-frozen in dry ice and stored at –80 °C.

### Mass photometry

Mass photometry assays were performed using a Refeyn OneMP instrument (Oxford, UK). Prior to sample loading, the camera lens was coated with immersion oil (Zeiss). A clean carrier slide (Refeyn) was then placed over the lens, followed by positioning a 6 well, ready-to-use sample cassette (Refeyn) on top of the slide. Each well was allocated for a separate sample. To initiate focusing, 15 µl of freshly prepared SEC buffer (25 mM HEPES-NaOH, pH 7.5, 500 mM KCl, 1 mM DTT) was pipetted into the selected well. Focusing was achieved and stabilized using a total internal reflection-based autofocus system, which remained active throughout the experiment. For protein size and molecular weight analysis, purified proteins were diluted to a final concentration of 240 nM (monomer concentration) using the SEC buffer. Then, 1 µl diluted protein was added to the buffer droplet in the well, yielding a final concentration of 15 nM. Once focus was stabilized, image acquisition began, with 60-sec movies recorded per sample. Data collection utilized Refeyn AcquiredMP (version 2024.1.1.0), and analysis was conducted on Refeyn DiscoverMP (version 2024.1.0.0). Contrast-to-mass calibration was performed using a BSA standard (Sigma), containing both monomeric and dimeric forms (66.5 and 132 kDa, respectively). Gaussian fitting of distribution peaks within DiscoverMP provided estimates of average molecular mass for each species. Graphs and visualizations were generated using GraphPad Prism 10 (version 10.3.0 (461) for Mac OS X).

### Crosslinking and mass spectrometry

For crosslinking of the SPO11 core complex with IHO1, a total reaction volume of 30 µl was prepared. The final concentrations of IHO1 and the SPO11–TOP6BL complex were 37.5 nM (tetramer concentration) and 60 nM, respectively. The crosslinking buffer contained 25 mM HEPES–NaOH (pH 7.5), 500 mM KCl, 10% glycerol, 2 mM DTT, 5 mM EDTA, and 1.5 mM disuccinimidyl suberate (DSS). The reaction was carried out at 37 °C for 30 min and subsequently quenched by addition of Tris–HCl (pH 7.5) to a final concentration of 100 mM. The sample was resuspended in 100 µl of 8 M urea and 200 mM EPPS buffer (pH 8.5), supplemented with protease inhibitors (Complete Mini EDTA-Free, Roche) and phosphatase inhibitor cocktails 2 and 3 (Sigma-Aldrich). Proteins were reduced by adding 1 µl of 500 mM TCEP to a final concentration of 5 mM and incubating at 25 °C for 30 min with shaking at 1,000 rpm on a Thermomixer (Thermo Fisher Scientific). Free cysteine residues were alkylated by adding 2-iodoacetamide (IAA) to a final concentration of 10 mM and incubating the samples in the dark at 25 °C for 30 min with shaking at 1,000 rpm. The reaction was quenched by adding DTT to a final concentration of 5 mM, followed by incubation at 25 °C for 15 min with shaking at 1,000 rpm. For enzymatic digestion, LysC was added at an enzyme-to-protein ratio of 1:100, and the mixture was incubated at 25 °C for 2 hr with shaking at 1,000 rpm. Ammonium bicarbonate (50 mM) was then added to reduce the urea concentration to 2 M. Sequencing-grade trypsin was added at an enzyme-to-protein ratio of 1:100, and the samples were incubated overnight at 37 °C with shaking at 1,150 rpm. The following day, an additional 500 ng of trypsin was added to each sample, followed by incubation at 37 °C for 2 hr with shaking at 1,150 rpm. Digestion was stopped by acidifying the samples to pH <3 using 50% trifluoroacetic acid (TFA). Peptides were desalted using C18 StageTips (Empore C18 extraction disks). StageTips were conditioned sequentially with 100 µl methanol, 100 µl 70% acetonitrile (ACN)/0.1% TFA, and twice with 100 µl 0.1% TFA. The peptides were loaded onto the conditioned StageTips and washed twice with 100 µl of 0.1% formic acid (FA). Peptides were eluted twice with 50 µl of 70% ACN/0.1% FA. Eluted peptides were dried under vacuum using a SpeedVac centrifuge, reconstituted in 12 μl of 0.1% FA, sonicated, and transferred to autosampler vials. Peptide concentrations were determined using a BioTek Synergy H1 (Agilent).

Peptides were separated on a 50 cm C18 column (Thermo Fisher ES903) using a gradient from 1.6% to 4% buffer B over 2 min, followed by an increase to 30% buffer B over 133 min, and then to 90% buffer B over 3 min, which was held for an additional 7 min (buffer A: 0.1% FA in HPLC-grade water; buffer B: ACN containing 0.1% FA). Separation was performed at a flow rate of 300 nL/min using a Vanquish Neo HPLC system (Thermo Fisher Scientific).

Mass spectrometry data were acquired on an Orbitrap Fusion Lumos mass spectrometer (Thermo Fisher Scientific) using a data-dependent acquisition (DDA) method with a 2 s cycle time. The method consisted of one MS1 scan at 60K resolution, an AGC target of 400,000, a maximum injection time of 50 ms, and a scan range of 380-1500 m/z. A charge state filter was applied to include charge states 4–8. MS2 scans were acquired using stepped collision energies of 21%, 26% and 31%, with a maximum injection time of 70 ms, an isolation window of 1.6 m/z, and a resolution of 30K.

Cross-linked peptides were identified using pLink3 software (version 3.0.16)^43^. Raw mass spectrometry data were searched with the following parameters: Cross-linker: DSS (+138.068 Da); database: customized database with mouse IHO1, SPO11 and TOP6BL sequence and reverse sequence added; enzyme: trypsin with up to 3 missed cleavages; precursor tolerance: 10 ppm; fragment tolerance: 20 ppm; fixed modification: carbamidomethyl [C] (+57.021 Da); variable modification: oxidation [M] (+15.995 Da) and deamidated [N] (+0.984 Da); filter tolerance: 10 ppm; separate false discovery rate (FDR) ≤5% at Peptide Pairs level. Identified crosslinks were visualized using the xiNET web platform^44^, and all crosslink assignments are listed in **Supplementary Table 1**.

### Atomic force microscopy imaging

For AFM imaging of full-length and KKRR mutant IHO1 bound to plasmid DNA, 6.25 nM protein was separately mixed with 1 nM pUC19 in a buffer containing 25 mM HEPES-NaOH, pH 7.5, 5 mM MgCl2, 50 mM NaCl and 10% glycerol. The mixtures were incubated at room temperature for 45 min. For sample preparation, 20 μl of either protein alone or protein-DNA mixture was deposited onto pretreated mica with poly-L-ornithine for 5 min. The sample-deposited mica was rinsed with 1–3 ml molecular biology grade deionized water and dried gently with a stream of argon. AFM images were captured using the Nanowizard V (JPK-Bruker) in AC Mode Imaging at room temperature. AFM probe (FMV-A, Bruker) with nominal frequencies of approximately 75 kHz and nominal spring constant of 3 N/m was used for imaging. Images were collected at a 1 Hz line rate with an image size of 1 × 1 μm at 512 × 512-pixel resolution. The images were processed with JPK Data Processing software (version 8.0.59.1).

### Oligonucleotide substrates

Oligonucleotide sequences are listed in **Extended Data Table 1**. Hairpin substrates with 2-nt 5′-overhangs (cb957), used for EMSAs, were first purified by native PAGE and subsequently labeled at the 5′ end with [γ-^32^P]-ATP (Perkin Elmer) by T4 polynucleotide kinase (NEB). The radiolabeled substrates were then annealed by heating followed by slow cooling. Annealed substrates were then extracted with an equal volume of phenol/chloroform/isoamyl alcohol (25:24:1), and the aqueous phase was collected. An additional extraction with an equal volume of chloroform was performed, and the aqueous phase was again collected. The phenol-chloroform-treated DNA was then precipitated by adding 3 M sodium acetate (pH 5.2) and 100% ethanol to final concentration of 0.3 M and 75%, respectively. The mixture was incubated at –20 °C overnight. Following precipitation, the DNA was pelleted by centrifugation at maximum speed for 20 min. After removing the supernatant, the DNA pellet was air-dried and resuspended in 30 µl of nuclease-free water. The linearized fluorescence-labeled substrates were obtained from IDT and dissolved in nuclease-free water to a final concentration of 100 μM.

Oligonucleotide substrates for EMSAs and SPO11 cleavage assays were selected from a preferred cutting site in the yeast genome, conforming precisely to the previously defined GNATNC motif (ZL1021)^6^. The 32-bp oligonucleotide substrate is self-complementary and flanked by A4 single-stranded DNA loops, which discourage end binding. Oligonucleotides were first purified using a 15% polyacrylamide-urea gel (Invitrogen) and labeled with [γ-^32^P]-ATP (Perkin Elmer) by T4 polynucleotide kinase. After labeling, the oligonucleotides were annealed and nicks were sealed with T4 DNA ligase. A second round of purification via 15% polyacrylamide-urea gel electrophoresis was performed to remove the unligated molecules. Prior to the assays, the oligonucleotides were reannealed by heating and gradual cooling.

### Electrophoretic mobility shift assays

For both hairpin and oligonucleotide cleavage substrates, 0.1 nM DNA substrates were incubated with the indicated concentration of SPO11 core complex or SPO11 alone in binding buffer (25 mM Tris-HCl pH 7.5, 7.5% glycerol, 50 mM NaCl, 2 mM DTT, 5 mM MgCl_2_, and 0.1 mg/ml BSA) at 4 °C for 30 min. The main experimental difference between the two DNA substrate types lies in the gel preparation. For oligonucleotide cleavage substrates, the gel was pre-run at 100 V for 20 min with 0.5× Tris-borate supplemented with 5 mM MgCl2, which also served as running buffer during electrophoresis. Both DNA substrates were resolved on 6% DNA retardation gels at 100 V for 40 min. Gels were dried, exposed to autoradiography plates, and visualized using phosphor imaging. For fluorescence-labeled DNA substrates (44 bp: ZL1138 and ZL1139, 70 bp: ZL1140 and ZL1141) used for IHO1-DNA binding affinity assays, 10 nM DNA substrates were incubated with varying concentrations of wild-type or mutant IHO1 proteins in a buffer of 25 mM HEPES-NaOH pH 7.5, 7.5% glycerol, 25 mM NaCl, 2 mM DTT, and 0.1 mg/ml BSA at 4 °C for 30 min. DNA substrates were resolved on 6% DNA retardation gels at 100 V for 40 min. Quantification was performed with GelBandFitter (https://doi.org/10.1002/elps.200800583). Apparent *K*d values for both substrates were calculated by nonlinear regression analysis in GraphPad Prism 10.

### DNA cleavage assays

The preparation of positively supercoiled and relaxed covalently closed pUC19 was previously described^6^. In brief, negatively supercoiled pUC19 was treated with reverse gyrase (a kind gift from S. Bahng of the K. Marians laboratory, MSK) and *E. coli* topoisomerase I (NEB) to generate positively supercoiled substrates. The resulting plasmids were purified using a QIAquick PCR clean kit (QIAGEN) following standard protocol. To generate linearized substrates, pUC19 was digested with a combination of EcoRI and SspI restriction enzyme. The linear DNA was then purified by agarose gel extraction using a QIAquick Gel Extraction Kit (QIAGEN) to eliminate uncut or partially digested plasmid forms.

Plasmid cleavage reactions were performed in a total volume of 70 µl using a buffer composed of 25 mM HEPES-NaOH pH 7.5, 1 mM DTT, 0.1 mg/ml BSA (Sigma), and 5 mM MnCl_2_ (or 5 mM MgCl_2_). For comparison of cleavage activity between SPO11 core complex and SPO11 alone, 4 ng/µl pUC19 DNA was first added in the reaction buffer, followed by recombinant SPO11 core complex or SPO11 alone (100 nM). For the plasmid competition assay, the protein was either mixed simultaneously with both plasmids, P1 (pUC19, 2.7 kb) and P2 (6.8 kb), or preincubated with one plasmid on ice for 5 min before the addition of the second plasmid. For the IHO1 stimulation experiments, IHO1 (37.5 nM tetramer) was first incubated with pUC19 DNA (4 ng/µl) on ice for 5 min. The SPO11 core complex or SPO11 alone (60 nM) was then added to the mixture. All the reactions were assembled on ice and then transferred to 37 °C to start the reaction. At each time point, 10 µl of the reaction mixture was withdrawn and quenched with 3 µl of 375 mM EDTA. Subsequently, 1 µl of proteinase K (20 mg/ml, Thermo Scientific) was added, and the mixture was incubated at 55 °C for 45 min. Each sample was then mixed with 3.6 µl of 6× DNA loading dye (NEB) and resolved on a 1.2 % agarose gel (Lonza) in 1× TAE buffer. Electrophoresis was performed for 100 min at 80 V using a vertical gel system (gel length 14.5 cm, CBS Scientific). Gels were stained with SYBR Gold (Invitrogen) for 20 min and imaged using a ChemiDoc MP imaging system (Bio-Rad).

Gel images were quantified using Image Lab (version 6.1.0 build 7) and GelBandFitter. The quantification methods have been described previously^6^. In summary, the exact number of the nicks could not be determined within nicked and DSB-containing substrates, and it is also not possible to distinguish whether bands between uncut and linearized plasmids arise from topoisomers or multiple DSB events. To simplify, substrate utilization was calculated as the sum of nicked circles and full-length linear molecules (DSBs) relative to the total DNA in each lane, after subtracting background levels of nicked DNA (no protein) observed in control reactions (method 1). When multiple DSBs were clearly present, indicated by a smear at later time points, substrate utilization for those lanes was alternatively quantified based on the disappearance of the supercoiled band compared to time zero (method 2). Details regarding which quantification method was applied for each dataset are provided in source data files associated with each graph. For visualization, substrate utilization curves were fitted using a two-phase association model in GraphPad Prism 10.

For oligonucleotide cleavage assays, reactions were carried out in a buffer containing 25 mM HEPES-NaOH pH 7.5, 1 mM DTT, 0.1 mg/ ml BSA (Sigma), 5 mM MnCl_2_, and 0.02 % NP-40. Reaction mixtures containing 10 nM SPO11–TOP6BL complex or SPO11 alone and 0.5 nM ^32^P-labeled oligonucleotide were pre-assembled on ice and then transferred to 37 °C to initiate cleavage. At each indicated time point, 5 µl of the reaction was removed and quenched with 1.2 µl of 375 mM EDTA, followed by digestion with 1 µl of proteinase K (30 min at 55 °C). Samples were separated on a 15 % polyacrylamide-urea gel in 1× TBE buffer (Invitrogen), run at 180 V for 50 min. Gels were dried, exposed to autoradiography plates, visualized using phosphor imaging and analyzed using GelBandFitter.

### In vitro condensation and colocalization assays

Condensates were assembled under cleavage reaction conditions. Briefly, 37.5 nM Alexa594-labeled IHO1 or its truncations were pre-incubated with 4 ng/µl pUC19 DNA in cleavage buffer (25 mM HEPES-NaOH pH 7.5, 1 mM DTT, 0.1 mg/ml BSA (Sigma), and 5 mM MnCl_2_) in the presence or absence of 5% PEG 8000 on ice for 5 min, followed by incubation at 37 °C for 10 min. For colocalization assays, IHO1 and its truncations were first diluted to 5 µl in SEC buffer adjusted to a final salt concentration of 360 mM KCl. After 5 min at room temperature, IHO1 was incubated with 150 ng supercoiled pUC19 plasmid DNA for an additional 5 min in final binding buffer containing 25 mM HEPES-NaOH pH 7.5, 5% glycerol, 120 mM KCl/NaCl, 2 mM DTT, 1 mg/ml BSA, 5 mM MgCl_2_, and 5% PEG 8000. The final concentration of IHO1 was 37.5 nM. Alexa488-labeled SPO11 core complex or SPO11 alone was then added to a final concentration of 60 nM, bringing the total reaction volume to 20 µl. Condensates were incubated at 37 °C for 30 min with gentle mixing every 5 min. Subsequently, 4 µl of the condensate mixture was applied to a microscope slide and covered with a coverslip.

Epifluorescent microscope images were acquired on a Zeiss Axio Observer Z1 Marianas Workstation, equipped with an ORCA-Flash 4.0 camera and DAPI, CFP, FITC, Texas Red and Cy5 filter sets, illuminated by an X-Cite NOVEM-S System light source, with 100X/1.4 NA oil immersion objective. Marianas Slidebook (Intelligent Imaging Innovations, 3i) software was used for acquisition. For each experimental condition, results were from two replicates, with 10–15 images per replicate acquired. Micrographs were analyzed with semi-automated scripts in Fiji^45^. For quantification of focus density and intensity, 129.24 × 129.24-µm (2,048 × 2,048-pixel) images were thresholded using semi-automated scripts. Foci were counted, and fluorescence intensity within each focus mask was integrated. Focus counts were normalized to 1,000 µm^2^. All images were manually inspected to verify automated focus assignments. For colocalization analysis, the display range of each fluorescence channel was adjusted to facilitate visualization of foci without altering the underlying pixel values. Colocalization was scored manually by examining composite images and toggling individual channels to assess spatial overlap between IHO1 and SPO11 signals. The same scoring criteria were applied across all experimental conditions. Colocalization percentages were calculated for each microscope field relative to the total number of IHO1 or SPO11 foci, respectively. Data were analyzed using R (4.5.2) and Graphpad Prism 11.

### TDP2-seq

In vitro cleavage reactions for sequencing were set up in a final volume of 70 µl containing 25 mM HEPES-NaOH (pH 7.5), 1 mM DTT, 0.1 mg/ml BSA and 5 mM MnCl_2_. Genomic DNA (2.5 µg), prepared from exponentially growing *S. cerevisiae* cells of the S288C background, was combined with this buffer on ice, and recombinant SPO11–TOP6BL was added to a final concentration of 150 nM in the absence or presence of 150 nM IHO1 tetramer. Reactions were incubated at 37 °C for 60 min and stopped with 1 µl proteinase K (Thermo Scientific, 20 mg/ml), followed by a 30-min incubation at 50 °C. DNA was recovered by ethanol precipitation.

Sequencing libraries were built with a modified version of the TDP2-seq protocol^6^. Cells were embedded in agarose plugs as described^46^. To map SPO11 cleavage sites made in vitro, the SPO11-digested DNA was cast into plugs together with wild-type C57BL/6J mouse testis cells (0.5– 1 million cells per plug), whose DNA served as carrier during library construction. Two plugs were prepared per experiment. After proteinase K and RNase A treatment, the plugs were equilibrated in TDP2 buffer following the TopoGEN protocol (50 mM Tris-HCl pH 8, 0.15 M NaCl, 10 mM MgCl_2_, 0.5 mM DTT, 30 µg/ml BSA, 2 mM ATP). They were then treated with purified human TDP2 (TopoGEN; 490 pmol per plug) at 37 °C for 45 min to strip covalently bound SPO11 from the DNA ends. The remaining steps were carried out as described^46^: end fill-in with T4 DNA polymerase (NEB), ligation of biotinylated adaptors, DNA purification, shearing, ligation of a second adaptor to the sheared end, and PCR amplification.

Libraries were sequenced on an Illumina NovaSeq X (paired-end, 100 bp) with Real Time Analysis software (v3.1 or v4.1) at the Integrated Genomics Operation of Memorial Sloan Kettering Cancer Center. BCL files were converted to FASTQ with the DRAGEN suite (v4.2.7). The sample size (n = 2 replicates) was chosen from earlier assessments of how reproducible these sequencing maps are^46^. No statistical method was used to predetermine sample size.

Reads were aligned to the *S. cerevisiae* reference genome (sacCer3) with modified versions of previously published custom pipelines^47^. Briefly, alignment used bowtie2 (v2.5.3)^48^ with -N 1 -X 1000. Only uniquely mapping reads were kept, and each was assigned to the nucleotide directly adjacent to the biotinylated adaptor. Statistical analyses were done in R (v4.2.3 and v4.3.2). Before downstream analysis, telomeres (the terminal 500 bp of each chromosome) and the ribosomal DNA (chrXII:459,400–460,900) were masked.

### Peak calling and base composition analyses

Peaks of DNA cleavage signal were called separately on the top and bottom strands as nucleotide positions with more than 15 reads per million mapped (RPM) of strand-specific reads in the *S. cerevisiae* TDP2-seq data. A position was not called as a peak if its read count was lower than that at the −1 position (top strand) or the +1 position (bottom strand), because reads at such positions may be falsely enriched when 5′ overhangs are incompletely filled in before adaptor ligation. Base composition was calculated on the strand from which each TDP2-seq read was sequenced. Bottom-strand peaks were therefore reoriented so that the nucleotide adjacent to the biotinylated adaptor falls at position −1 relative to the dyad axis on the top strand. Sequence logos were drawn with ggseqlogo (v0.2)^49^, with base-composition bias corrected for the genome-average G+C content.

### Sample preparation and cryo-EM data collection

The hairpin DNA used for structural determination was identical to that previously used to determine the yeast Spo11 core complex structure^15^. The sequence is 5′-TAGCAATGTAATCGTCTATGACGTTAACGTCATAGACGATTACATTGC. The DNA and SPO11–TOP6BL were pre-incubated on ice for 30 min under low-salt conditions (approximately 100 mM KCl) in the presence of 5 mM Mg^2+^. The mixture was then subjected to SEC. Peak fractions were collected and analyzed by SDS-PAGE. Fractions containing both SPO11 and TOP6BL were pooled and concentrated to a final concentration of 4 mg ml^-1^.

Prior to grid preparation, fluorinated octyl-maltoside (FOM) was added to the SPO11–TOP6BL–DNA complex to a final concentration of 5 mM. A 4 μl aliquot of the sample was immediately applied onto glow-discharged UltrAuFoil 300 mesh R 1.2/1.3 grids (Quantifoil). Grids were blotted for 2.5 s at 6 °C and 100 % humidity then plunge-frozen into liquid ethane using a Vitrobot Mark IV system (FEI).

Cryo-EM data were collected on a Titan Krios G4 transmission electron microscope (FEI) operated at 300 kV and equipped with a Falcon 4i electron detector. Data collection was performed using EPU software. The defocus ranges were set from -1.0 to -2.0 μm, with a pixel size of 0.725 Å and a total accumulated dose of about 60 e^−^ Å^−2^.

### Cryo-EM image processing and 3D reconstruction

A total of 8,636 raw movie stacks were collected. All subsequent image processing was performed using cryoSPARC v3.3.0^50^ and RELION 5.0^51^. Movie frames were subjected to patch-based motion correction with dose-weighting and two-fold binning using the Patch Motion Correction algorithm. The contrast transfer function (CTF) parameters of the dose-weighted, motion-corrected micrographs were estimated using Patch CTF. Particles were initially picked using the Blob Picker. A total of 2,193,210 particles were automatically picked and extracted. Following two rounds of reference-free 2D classification, 439,395 particles were selected for ab initio reconstruction and heterogeneous refinement. Four classes were specified, among which only one class contained the DNA-bound complex. To further resolve conformational heterogeneity within the SPO11–TOP6BL–DNA complex, an additional round of ab initio reconstruction and heterogeneous refinement was performed. This procedure yielded two distinct classes of the SPO11–TOP6BL–DNA complex. To increase particle numbers for each class, Topaz-based particle picking was employed. This resulted in one class containing 141,381 particles and a second class containing 120,513 particles. Particles from these two classes were subjected to homogeneous and non-uniform refinement, yielding density maps at 4.2 Å and 5.9 Å resolution, respectively. To further improve the 4.2 Å map, the corresponding particles were exported to RELION for additional processing. Subsequent Bayesian polishing and CTF refinement improved the final map resolution to 3.2 Å. All reported resolutions were estimated using gold-standard refinement procedures with a Fourier shell correlation (FSC) cutoff of 0.143.

Initial models were generated using AlphaFold3 (https://golgi.sandbox.google.com)^52^. Individual subunits were rigid-body fitted into the cryo-EM density using UCSF Chimera^53^. Regions of poor fit were manually rebuilt in Coot^54^, and side chains were adjusted according to the density. Real-space refinement was performed in Phenix^55^ with geometry and secondary-structure restraints applied. Figures and movies were prepared using ChimeraX^56^. Data collection, refinement and validation statistics are provided in **Extended Data Table 2**.

### AlphaFold 3 prediction

The IHO1 tetramer models were predicted using the AlphaFold 3 online server (https://golgi.sandbox.google.com). The input consisted of four full-length mouse IHO1 sequences (Uniprot: Q6PDM4), and five models were generated. In all models, the coiled-coil domain of IHO1 adopted a highly similar configuration. In contrast, the N- and C-terminal regions showed substantial variability, consistent with their predicted intrinsic disorder. Structural alignments, analysis, and figure preparation were performed in Chimera (version 1.18)^53^ and ChimeraX (version 1.8).

### Generative AI use

ChatGPT (version 5.2, OpenAI) and Claude Sonnet 4 and 5 (Anthropic, San Francisco, CA, USA) were used to assist in drafting and editing text. Claude Science (Anthropic, San Francisco, CA, USA; beta version, accessed September 24, 2026), running Claude Sonnet 5, was used to cross-check figures and text against structural models for accuracy. After using these tools, the authors reviewed and edited the content for accuracy and take full responsibility for the content of the published article.

## Acknowledgments

We thank Zhiying Zhang, Jason De La Cruz and Sagnik Sen (MSK Cryo-EM Core Facility) for assistance with cryo-EM data collection; Buren Li (MSK) for suggestions in cryo-EM data processing; and Meret Arter (MSK) for initial work and technical advice on TDP2 sequencing experiments. We are indebted to MSK core facilities: Nada Wahman (Molecular Cytology Core) for help with AFM imaging; Mara Monetti, Zhuoning Li and Arsalan Hashmi (Proteomics Core) for the XL-MS analysis; and the Integrated Genomics Operation (IGO) for performing the sequencing. MSK core facilities are supported by National Cancer Institute Cancer Center support grant P30 CA08748. D.J.P. was supported by a Program Project grant from Blood Cancer United. This work was supported by NIH grants R35 GM118092 (to S.K.) and R01 HD110120 (to S.K. and D.J.P.).

## Author contributions

S.K. and L.Z. conceived the project. L.Z., T.L. and S.K. designed experiments. L.Z. and T.L. performed all the microscopy experiments. L.Z. and Y.W. conducted the sequencing experiments. L.Z., Z.Z., R.A. and A.A. purified the protein. All other experiments were performed by L.Z. S.K. contributed to analysis of all data. S.K. and D.J.P. supervised the research. L.Z. and S.K. prepared figures. S.K. wrote the manuscript, with input on the cryo-EM sections from L.Z. and D.J.P. All authors edited the manuscript. S.K. and D.J.P. secured funding.

## Data availability

The atomic coordinates and cryo-EM density maps for the SPO11–TOP6BL–DNA complex (state I) (PDB: 12OV and EMDB: EMD-76652) and (state II) (PDB: 12PA and EMDB: EMD-76657) were deposited to the Research Collaboratory for Structural Bioinformatics PDB and EM Data Bank, respectively. Raw and processed TDP2-seq data were deposited at the Gene Expression Omnibus (accession number GSE355873).

