## Supplemental information for "IHO1 stimulates meiotic recombination initiation by SPO11–TOP6BL complexes"

* Correspondence to s-keeney@ski.mskcc.org

**This PDF file includes:**

Extended Data Figures 1–8
Extended Data Tables 1 and 2
Legends to Supplemental Movies 1 and 2

**Separate file:**
Crosslinking mass spectrometry data are provided separately (Supplementary Table 1)

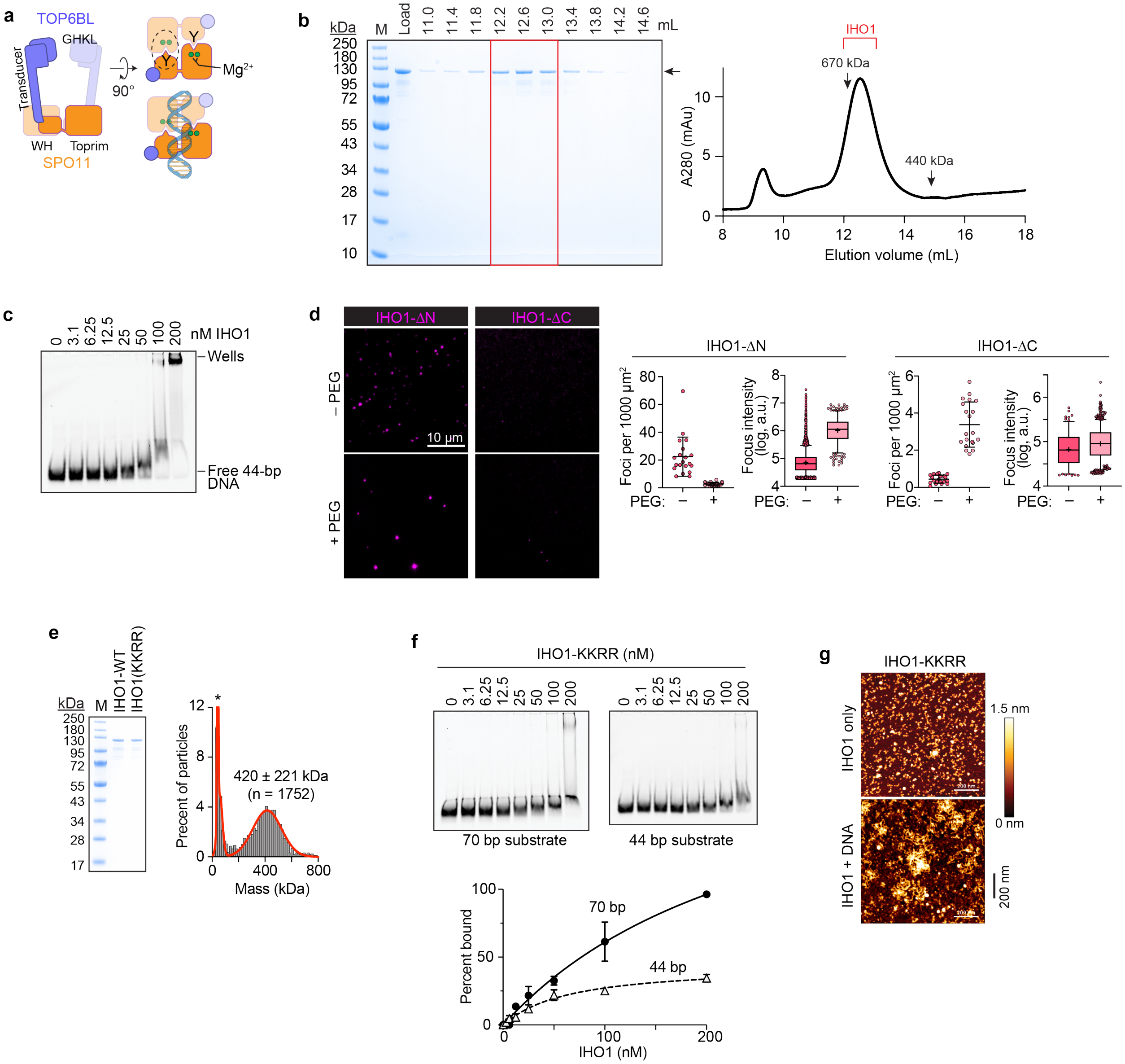

**Extended Data Fig. 1 | DNA binding by purified IHO1 tetramers.**

**a,** Arrangement of the presumptive pre-DSB holoenzyme comprising a pair of SPO11–TOP6BL complexes. Left, side view. Right, top views (± DNA) down onto the DNA-binding channel. Catalytic tyrosine (Y), metal-binding pocket, and hybrid active site (dashed circle) are shown. Figure adapted from ref.[15] (CC-BY 4.0 license).

**b**, Size-exclusion chromatography of recombinant IHO1 after anti-FLAG affinity purification. Left, Coomassie-stained SDS-PAGE gel of the indicated fractions; arrow indicates full-length MBP-IHO1-FLAG. Right, UV absorbance profile (280 nm) of the chromatogram. Elution positions of size standards analyzed in a separate calibration run are indicated (arrows). The elongated configuration of IHO1 tetramers presumably accounts for their early elution compared to the globular standards.

**c**, Representative EMSA of IHO1 binding to a 44-bp duplex DNA substrate. Quantification is in **Fig. 1d**.

**d**, Effects on condensate formation from deleting the IHO1 N-terminal IDR or C-terminal IDR. Representative fluorescence micrographs are shown at left for Alexa594-labeled IHO1 truncation mutant protein mixed with plasmid DNA in the absence or presence of 5% PEG 8000. Quantification is shown at the right of focus numbers (points represent the focus density from each of n = 20 images) and intensity (IHO1-ΔN, n = 7493 and 934 foci without and with PEG, respectively; IHO1-ΔC, n = 146 and 1129 foci).

Error bars and box plots are as described in the legend to **Fig. 1f**. Note that IHO1-ΔN is effective at making foci, and PEG causes condensates to coalesce into fewer but much brighter foci, similar to the full-length protein (**Fig. 1f**). In contrast, IHO1-ΔC makes only a small number of foci; PEG results in a small increase in focus number without much increase in focus intensity, demonstrating defects in both basal condensate assembly and coalescence under molecular crowding conditions.

**e**, Purification of IHO1-KKRR mutant tetramers. Left, a representative Coomassie-stained gel comparing wild-type (WT) and KKRR mutant MBP-IHO1-FLAG proteins (500 ng each). Right, mass photometry consistent with tetrameric stoichiometry of the mutant protein (labeling as described in the legend to **Fig. 1c**).

**f**, Reduced DNA binding by IHO1-KKRR mutant protein. Representative gel images of EMSAs of IHO1 binding to radiolabeled 70-bp and 44-bp duplex DNA substrates are shown above. Quantification (mean ± range of n = 2 experiments) is shown below. Compare with DNA binding by wild-type protein in **Fig. 1d**.

**g**, AFM images of IHO1-KKRR mutant protein alone (top) and in the presence of plasmid DNA (bottom).

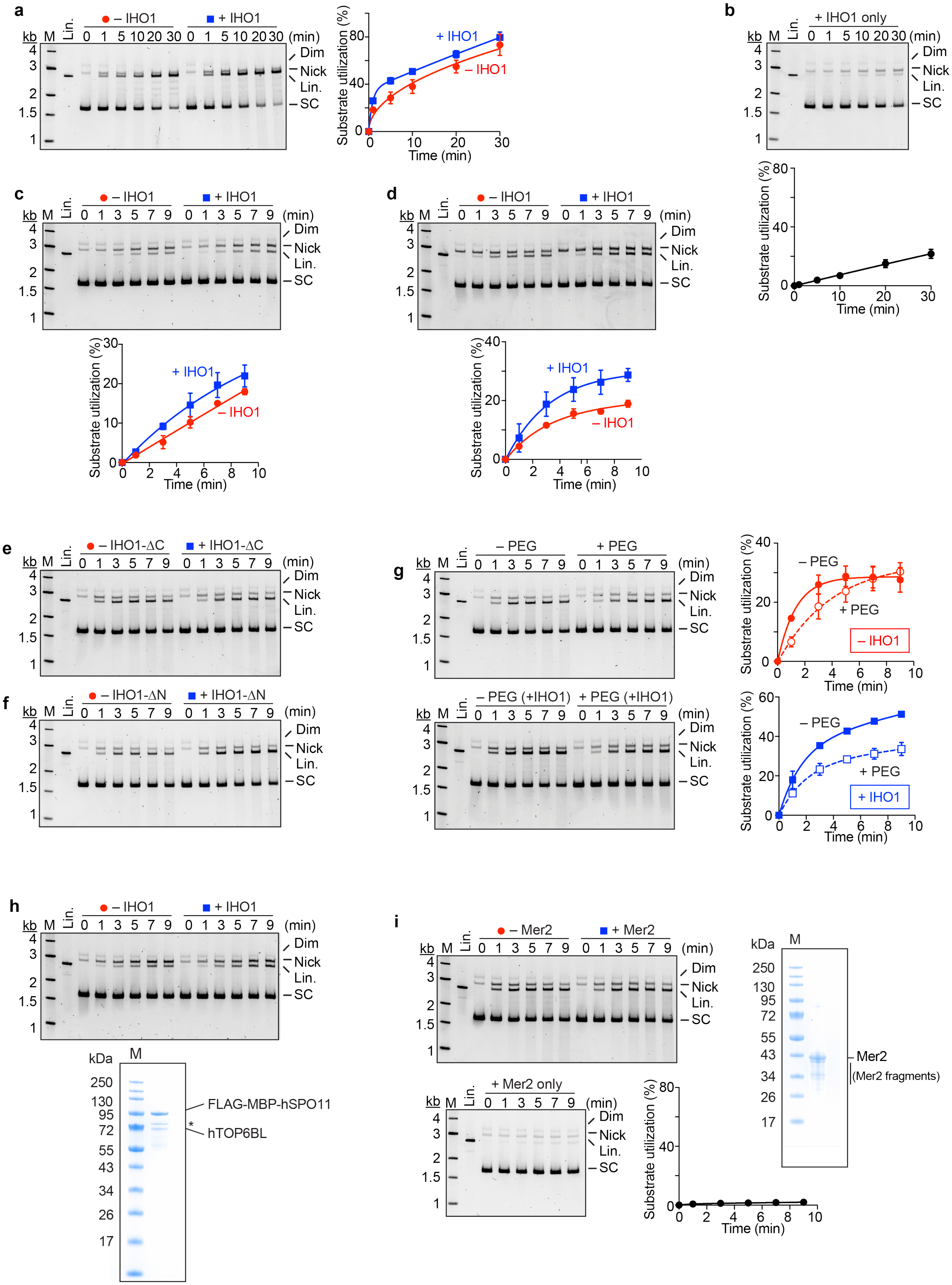

a
– IHO1
+ IHO1
kb M Lin. 0 1 5 10 20 30 0 1 5 10 20 30 (min)
4
3
2
1.5
1
Dim
Nick
Lin.
SC
Substrate utilization (%)
80
40
0
+ IHO1
– IHO1
0 10 20 30
Time (min)
b
+ IHO1 only
kb M Lin. 0 1 5 10 20 30 (min)
4
3
2
1.5
1
Dim
Nick
Lin.
SC
Substrate utilization (%)
80
40
0
0 10 20 30
Time (min)
c
– IHO1
+ IHO1
kb M Lin. 0 1 3 5 7 9 0 1 3 5 7 9 (min)
4
3
2
1.5
1
Dim
Nick
Lin.
SC
Substrate utilization (%)
30
20
10
0
+ IHO1
– IHO1
0 2 4 6 8 10
Time (min)
d
– IHO1
+ IHO1
kb M Lin. 0 1 3 5 7 9 0 1 3 5 7 9 (min)
4
3
2
1.5
1
Dim
Nick
Lin.
SC
Substrate utilization (%)
40
20
0
+ IHO1
– IHO1
0 2 4 6 8 10
Time (min)
e
– IHO1-ΔC
+ IHO1-ΔC
kb M Lin. 0 1 3 5 7 9 0 1 3 5 7 9 (min)
4
3
2
1.5
1
Dim
Nick
Lin.
SC
f
– IHO1-ΔN
+ IHO1-ΔN
kb M Lin. 0 1 3 5 7 9 0 1 3 5 7 9 (min)
4
3
2
1.5
1
Dim
Nick
Lin.
SC
g
– PEG
+ PEG
kb M Lin. 0 1 3 5 7 9 0 1 3 5 7 9 (min)
4
3
2
1.5
1
Dim
Nick
Lin.
SC
Substrate utilization (%)
40
20
0
– PEG
+ PEG
– IHO1
0 2 4 6 8 10
Time (min)
– PEG (+IHO1)
+ PEG (+IHO1)
kb M Lin. 0 1 3 5 7 9 0 1 3 5 7 9 (min)
4
3
2
1.5
1
Dim
Nick
Lin.
SC
Substrate utilization (%)
60
40
20
0
– PEG
+ PEG
+ IHO1
0 2 4 6 8 10
Time (min)
h
– IHO1
+ IHO1
kb M Lin. 0 1 3 5 7 9 0 1 3 5 7 9 (min)
4
3
2
1.5
1
Dim
Nick
Lin.
SC
kDa M
250
130
95
72
55
43
34
26
17
FLAG-MBP-hSPO11
*
hTOP6BL
i
– Mer2
+ Mer2
kb M Lin. 0 1 3 5 7 9 0 1 3 5 7 9 (min)
4
3
2
1.5
1
Dim
Nick
Lin.
SC
kDa M
250
130
95
72
55
43
34
26
17
Mer2
(Mer2 fragments)
+ Mer2 only
kb M Lin. 0 1 3 5 7 9 (min)
4
3
2
1.5
1
Dim
Nick
Lin.
SC
Substrate utilization (%)
80
40
0
0 2 4 6 8 10
Time (min)

**Extended Data Fig. 2 | Further characterization of IHO1-mediated stimulation of SPO11–TOP6BL.**
In all panels, unless indicated otherwise, reactions contained 4 ng/µl pUC19 DNA, 60 nM SPO11–TOP6BL, and 5 mM $MnCl_2$, with or without 37.5 nM IHO1 or Mer2. DNA species on the representative agarose gel images are labeled as described in the legend to **Fig. 2a**.

**a**, Longer time course of DNA cleavage (n = 3 experiments). Note that the smear of lower molecular weight cleavage products at later time points (≥10 min) is more prominent in the presence of IHO1 than in its absence.

**b**, Contaminating DNA cleavage activity in purified IHO1 preparations (n = 2 experiments).

**c**, IHO1 stimulation of the weaker cleavage activity that occurs with 5 mM $MgCl_2$ instead of $MnCl_2$ (n = 2 experiments).

**d**, IHO1 stimulation of cleavage of positively supercoiled substrates (n = 2 experiments).

**e,f**, Representative gels for the experiments with IHO1-ΔC (panel e) and IHO1-ΔN (panel f). See **Fig. 2b,c** for quantification.

**g**, PEG slows the basal SPO11–TOP6BL cleavage activity (without IHO1, top) and IHO1-stimulated activity (bottom). Where indicated, reactions contained 5% PEG 8000 (n = 2 experiments per condition).

**h**, Mouse IHO1 stimulates human SPO11–TOP6BL complexes. Top, a representative agarose gel of cleavage time courses (quantification in **Fig. 2e**). Bottom, a Coomassie-stained SDS-PAGE gel of the purified human proteins (500 ng). The asterisk indicates HSP70 contaminant.

**i**, Yeast Mer2 does not stimulate mouse SPO11–TOP6BL. Top left, a representative agarose gel of cleavage time courses (quantification in **Fig. 2f**). Right, a Coomassie-stained SDS-PAGE gel of the purified yeast Mer2 (600 ng). Bottom, representative agarose gel (left) and quantification (right) of background DNA cleavage activity of the purified Mer2 protein preparation (n = 2 experiments).

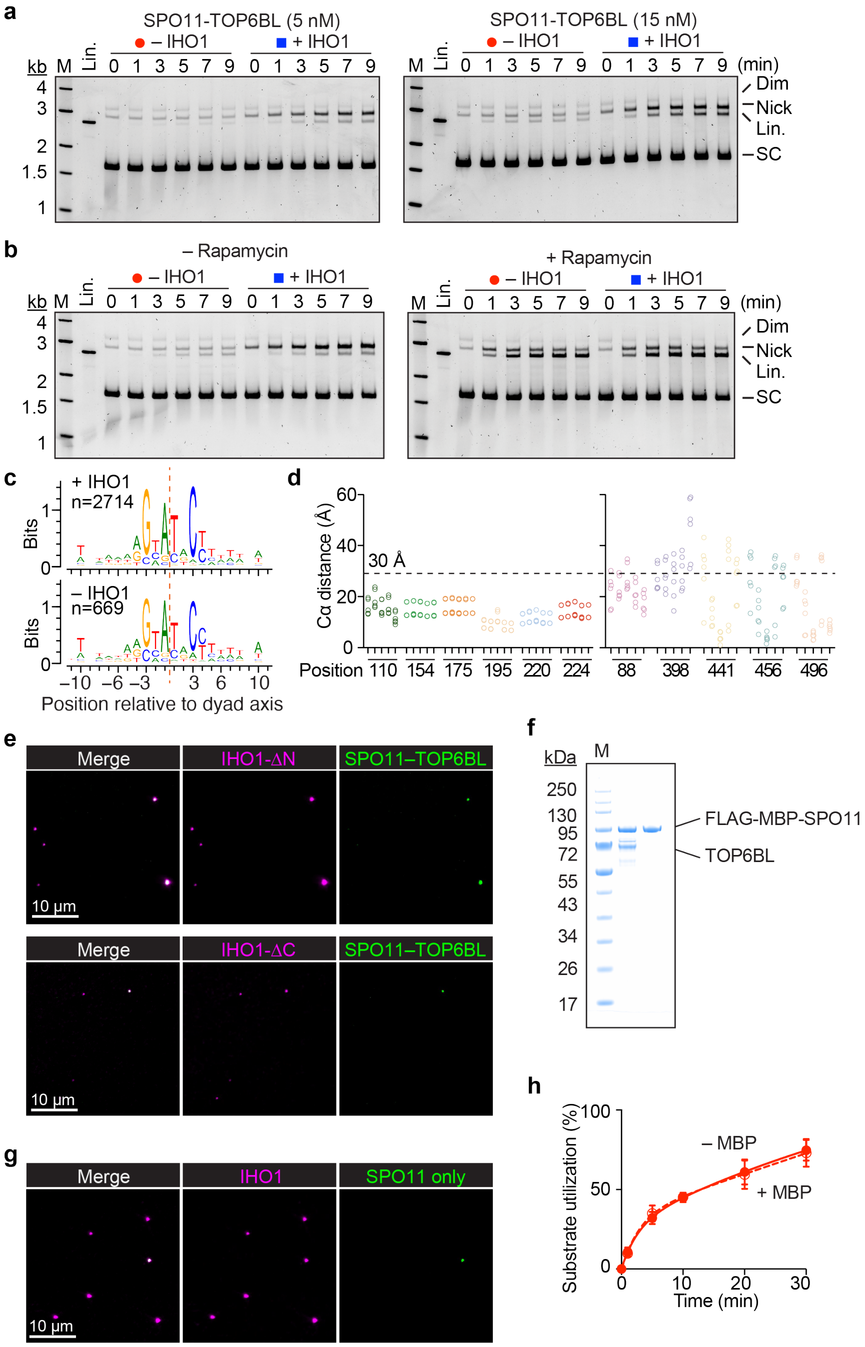

**Extended Data Fig. 3 | Effects of IHO1 on DNA cleavage by SPO11–TOP6BL.**

**a**, Representative gels of DNA cleavage time courses at reduced SPO11–TOP6BL concentration. Quantification is in **Fig. 3a**.

**b**, Representative gels of DNA cleavage time courses of FKBP-SPO11–TOP6BL and FRB-SPO11–TOP6BL complexes with or without 5 µM rapamycin. Quantification is in **Fig. 3b**.

**c**, IHO1 does not alter the base composition bias of SPO11–TOP6BL-generated DSBs. Sequence logos show the base composition biases around cleavage sites on yeast genomic DNA mapped by TDP2 sequencing (numbers of sequence read peaks (n) indicated). The dashed red vertical line indicates the dyad axis at the center of the cleavage site.

**d**, Predicted distances between residues in IHO1 involved in crosslink self-interactions (red loops in **Fig. 3c**). For each self-linked residue, all possible interchain Cα distances within an AlphaFold3 tetramer model were measured (six pairwise distances). To demonstrate reproducibility across models, distances were compiled separately for each of the five top models produced. Residues numbered between 110 and 224 are within the coiled-coil region, residue 88 is in the N-terminal IDR, and the remaining residues are in the C-terminal IDR. A distance of ~30 Å is considered compatible with the crosslinker. Residues within the coiled-coil region showed distances that were all within crosslinker-compatible range and that were similar across the five AlphaFold3 models, providing experimental support for the models. In contrast, residues from the N- and C-terminal IDRs displayed considerable variability in predicted distances, reflecting the low confidence of the structural predictions for these regions. Nonetheless, most predicted distances fell within the crosslinker-compatible range, suggesting that some of the AlphaFold3 models may capture bona fide configurations.

**e**, Representative fluorescence micrographs of IHO1-ΔN and -ΔC condensates mixed with SPO11–TOP6BL. Quantification is in **Fig. 3f**.

**f**, Purification of SPO11 alone. A Coomassie-stained gel is shown comparing purified FLAG-MBP-SPO11 alone and FLAG-MBP-SPO11–TOP6BL complexes (10 µl of 80 nM protein loaded in each lane). Because DNA cleavage activity is strongly dependent on the relative amounts of protein and DNA (e.g., **Fig. 3a**), it is critical that the SPO11 protein molarity is precisely matched when comparing activities between SPO11-only and SPO11–TOP6BL complexes. The equivalent Coomassie staining intensity for the SPO11 band in each preparation verifies that the concentrations are appropriately matched.

**g**, Representative fluorescence micrographs showing that wild-type IHO1 nucleoprotein condensates recruit SPO11 less efficiently in the absence of TOP6BL. Quantification is in **Fig. 3f**.

**h**, Similar DNA cleavage activity of FLAG-SPO11–TOP6BL (data from ref.[6], n = 3 experiments) and FLAG-MBP-SPO11–TOP6BL (this study, duplicated from **Fig. 4b**, n = 2 experiments) on negatively supercoiled plasmid DNA. Reactions contained 4 ng/µl pUC19 DNA, 100 nM SPO11–TOP6BL, and 5 mM $MnCl_2$.

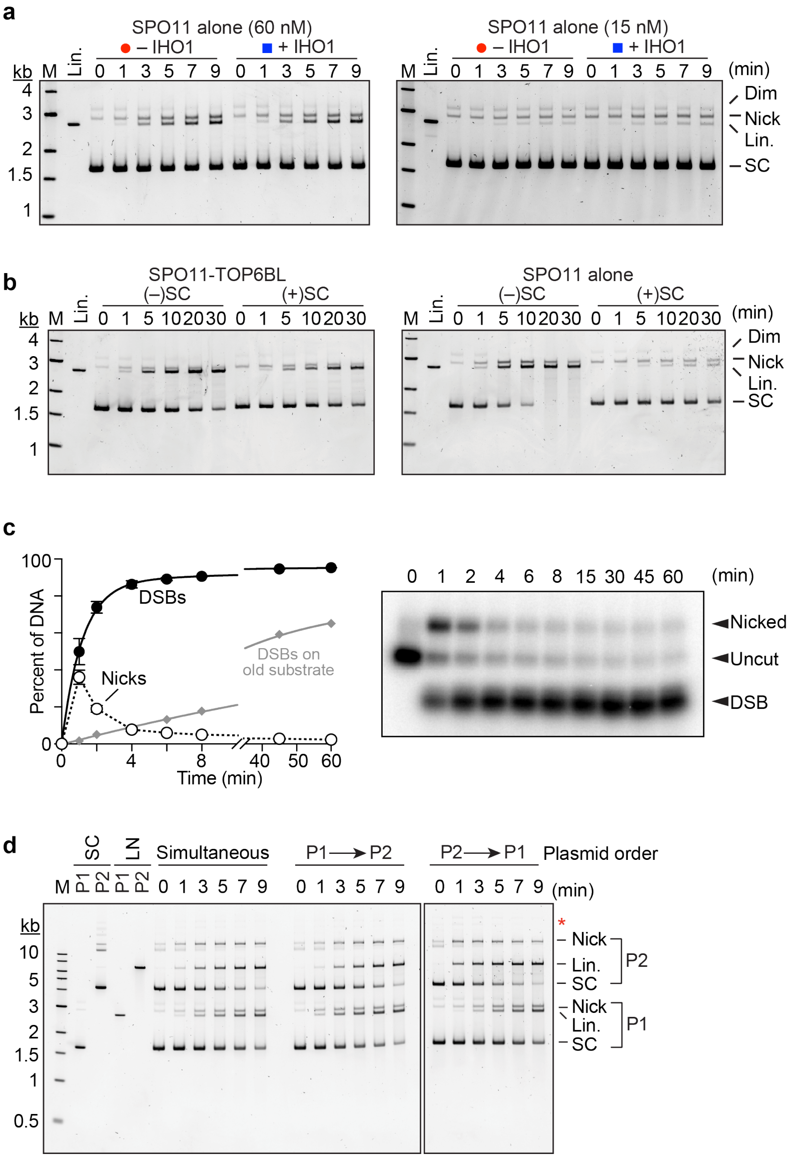

**Extended Data Fig. 4 | Comparison of SPO11 alone to SPO11–TOP6BL complexes.**

**a**, Representative gels of DNA cleavage time courses of the indicated concentrations of MBP-SPO11 alone. Quantification is in **Fig. 4a**.

**b**, Representative gels of DNA cleavage time courses of MBP-SPO11–TOP6BL or MBP-SPO11 alone on negatively or positively supercoiled substrates. Quantification is in **Fig. 4b**.

**c**, Comparison of cleavage rates on new and original oligonucleotide substrates. SPO11–TOP6BL complexes (10 nM; no MBP tag) were incubated with 0.5 nM radiolabeled 32-bp optimized substrate (schematic in **Fig. 4c**). Representative gel and quantification (n = 2 experiments) are shown. Cleavage data for the original 42-bp substrate are reproduced from ref.[6] for comparison. Note that inclusion of an MBP tag on SPO11 results in slightly reduced cleavage rate by SPO11–TOP6BL complexes on the optimized substrate (compare this panel to **Fig. 4c**).

**d**, Representative gel for the substrate order-of-addition experiment in **Fig. 4g**. Supercoiled (SC) or linear (LN) plasmids were run as size markers. Asterisk, likely P2 multimers.

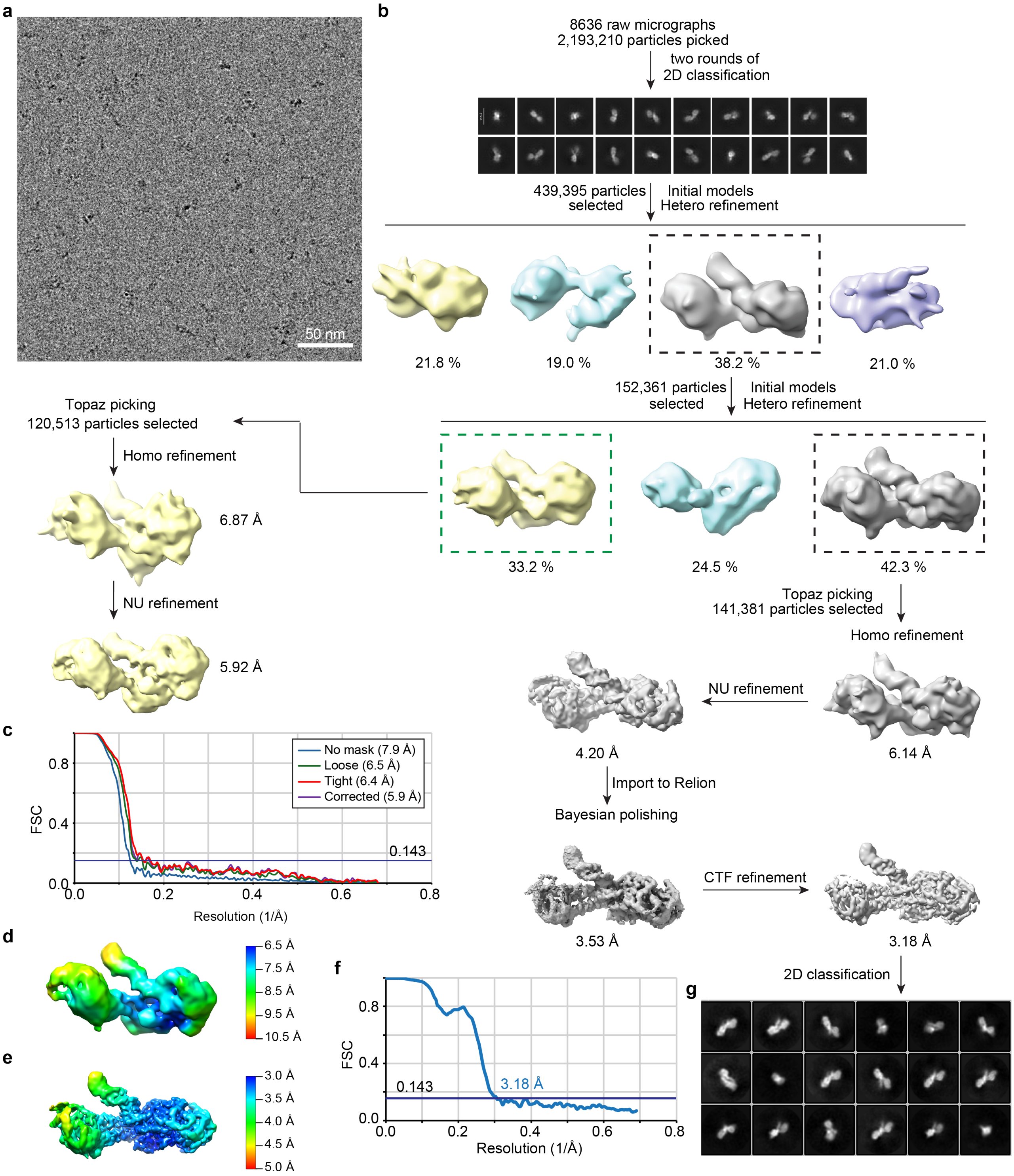

**Extended Data Fig. 5 | Cryo-EM data processing workflow.**
**a,** Representative cryo-EM micrograph of the SPO11–TOP6BL–DNA complex.
**b,** Image-processing workflow in cryoSPARC and RELION.
**c,** Gold-standard Fourier shell correlation (FSC) curves for the state II map, calculated with different masking conditions (no mask, loose mask, tight mask and mask-corrected). The resolution was estimated at the FSC = 0.143 criterion.

**d,e,** Final local resolution estimation of the density maps of states II (panel d) and I (panel e).
**f,** FSC curve of the final state I map, with a resolution of 3.18 Å at the FSC = 0.143 cutoff.
**g,** Representative 2D class averages from the final particle set.

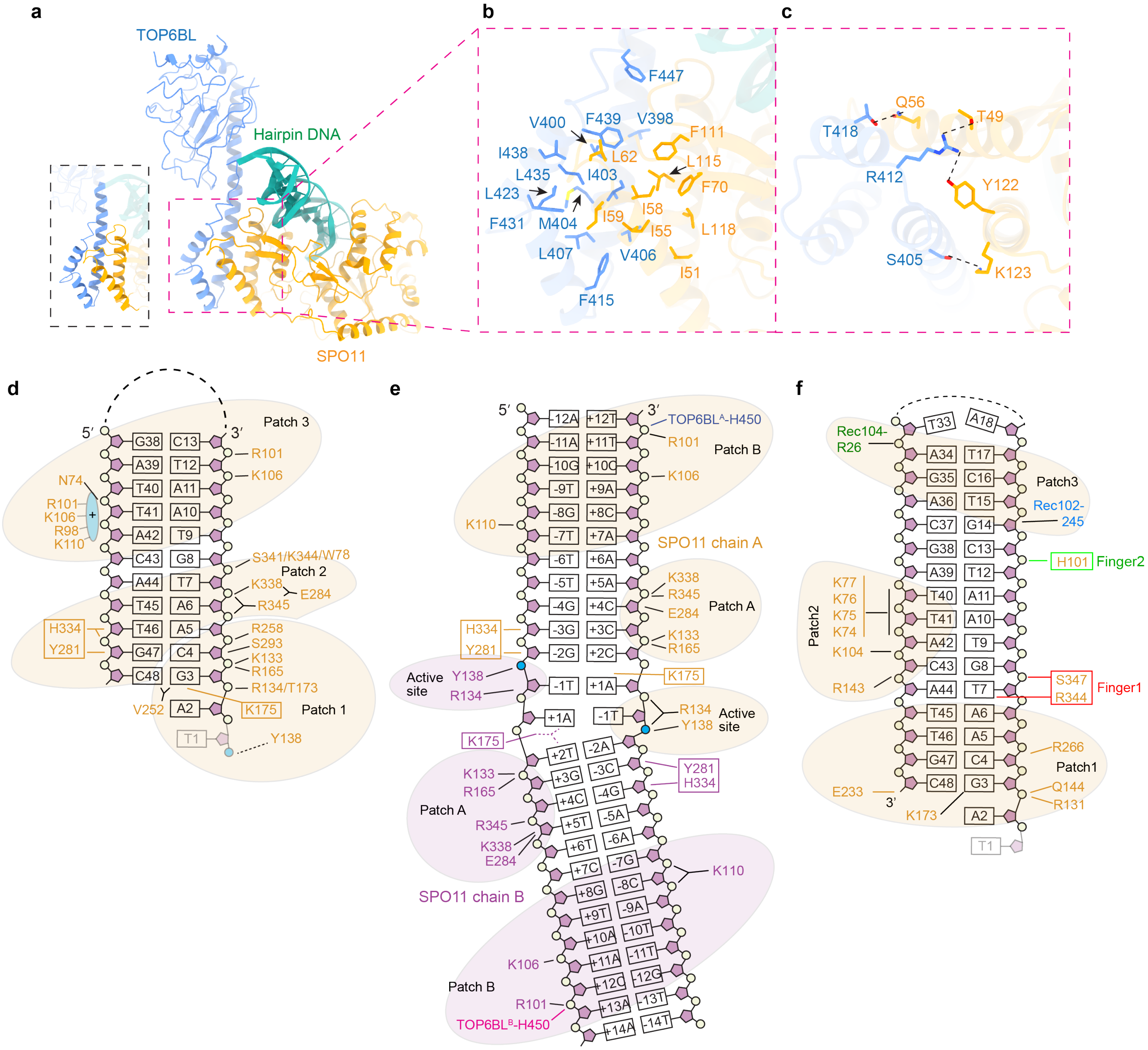

**Extended Data Fig. 6 | SPO11 interactions with TOP6BL and DNA.**
**a–c**, Overall view (panel a) and detailed views (panels b,c) of the SPO11–TOP6BL interface, showing hydrophobic (panel b) and polar (panel c) contacts between residues from SPO11 (orange) and TOP6BL (blue). As previously predicted by AlphaFold3 models[6,8] and similar to the structures of the yeast Spo11–Rec102 and archaeal Top6A–Top6B interfaces[9,11,15,57], SPO11 and TOP6BL interact through the WH domain of SPO11 and the transducer domain of TOP6BL, primarily via hydrophobic interactions. These contacts are mediated by two pairs of helices that assemble into a four-helix bundle. One pair of helices is from the transducer domain of TOP6BL and consists of a long straight helix together with a skewed helix (residues 412-448), forming a characteristic J-shaped structure (panel a). The other pair arises from the WH domain of SPO11 and adopts a V-shaped configuration composed of two short helices (panel a). At the core of the interface, thirteen residues from TOP6BL (V398, V400, I403, M404, V406, L407, F415, L423, F431, L435, I438, F439, F447) and nine residues from SPO11 (I51, I55, I58, I59, L62, F70, F111, L115, L118) form a hydrophobic cavity and stabilize the complex (panel b). At the periphery of this cavity, additional polar interactions further reinforce the interface, with S405 and T418 of TOP6BL forming

specific hydrogen bonds with K123 and Q56 of SPO11, respectively (panel c). In addition, R412 of TOP6BL engages in polar interactions with both T49 and Y122 of SPO11 (panel c).

**d–f**, Contacts between the DNA and SPO11 amino acid side chains in the cryo-EM structure of this study (panel d), from AlphaFold3 predicted structures of the pre-DSB dimer of SPO11–TOP6BL complexes bound to duplex DNA (panel e, adapted from ref.[6]), and from the cryo-EM structures of yeast Spo11 core complexes bound to a DNA end (panel f, adapted from ref.[15]). Groups of residues described in the main text (panel d) or in the respective publications (panels e and f) are shaded; boxed residues are predicted to occupy the minor groove. All residues are from SPO11 except H450 from TOP6BL in panel e and R26 of Rec104 and R245 of Rec102 in panel f. Bases in panels d and f are numbered from the 5’ end of the hairpin substrate; bases in panel e are numbered relative to the presumed dyad axis, with scissile phosphates shown in blue.

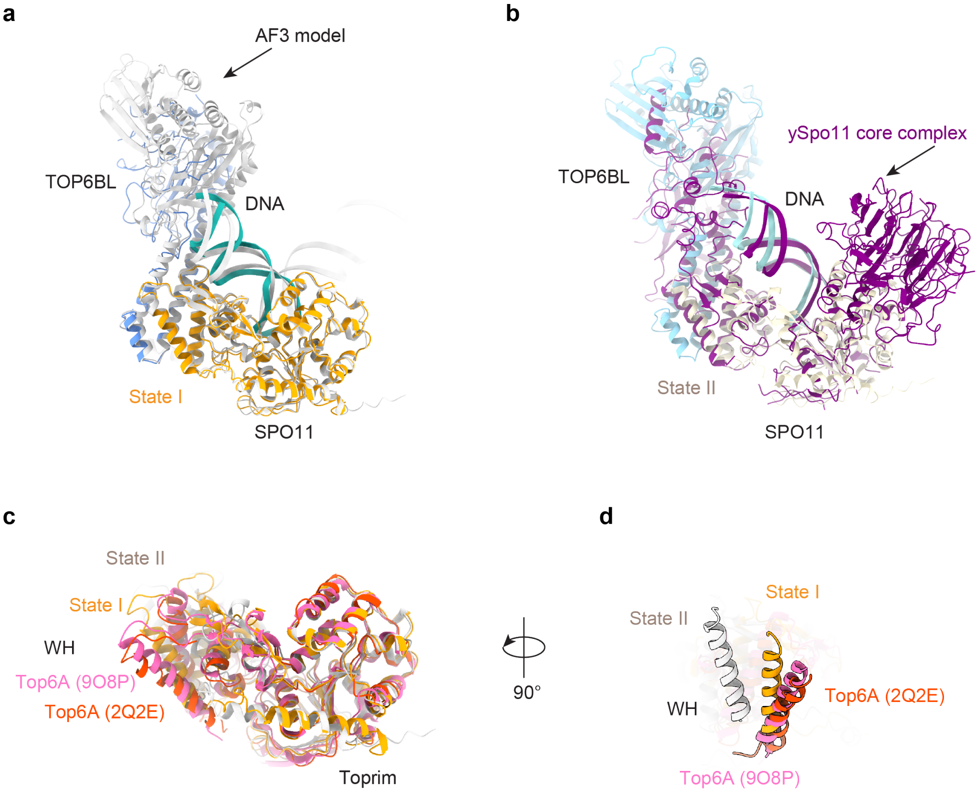

**Extended Data Fig. 7 | Comparisons of SPO11 structures.**
All alignments in this figure use the Toprim domains as the reference.
**a**, Comparison of SPO11 in the state I cryo-EM structure to the conformation of SPO11 in the AlphaFold3-predicted pre-DSB complex[6].
**b**, Comparison of SPO11 in the state II cryo-EM structure to the conformation of yeast Spo11 in the cryo-EM structure of the Spo11 core complex bound to a DNA end[15].
**c,d**, Comparison of SPO11 in the cryo-EM structures to archaeal Top6A in holoenzyme crystal (PDB: 2Q2E[9]) or cryo-EM (PDB: 9O8P[40]) structures. Panel c shows an overview alignment and panel d shows a detail view of equivalent alpha helices from the WH domains (residues 45–63 from SPO11 and 11–32 from Top6A).

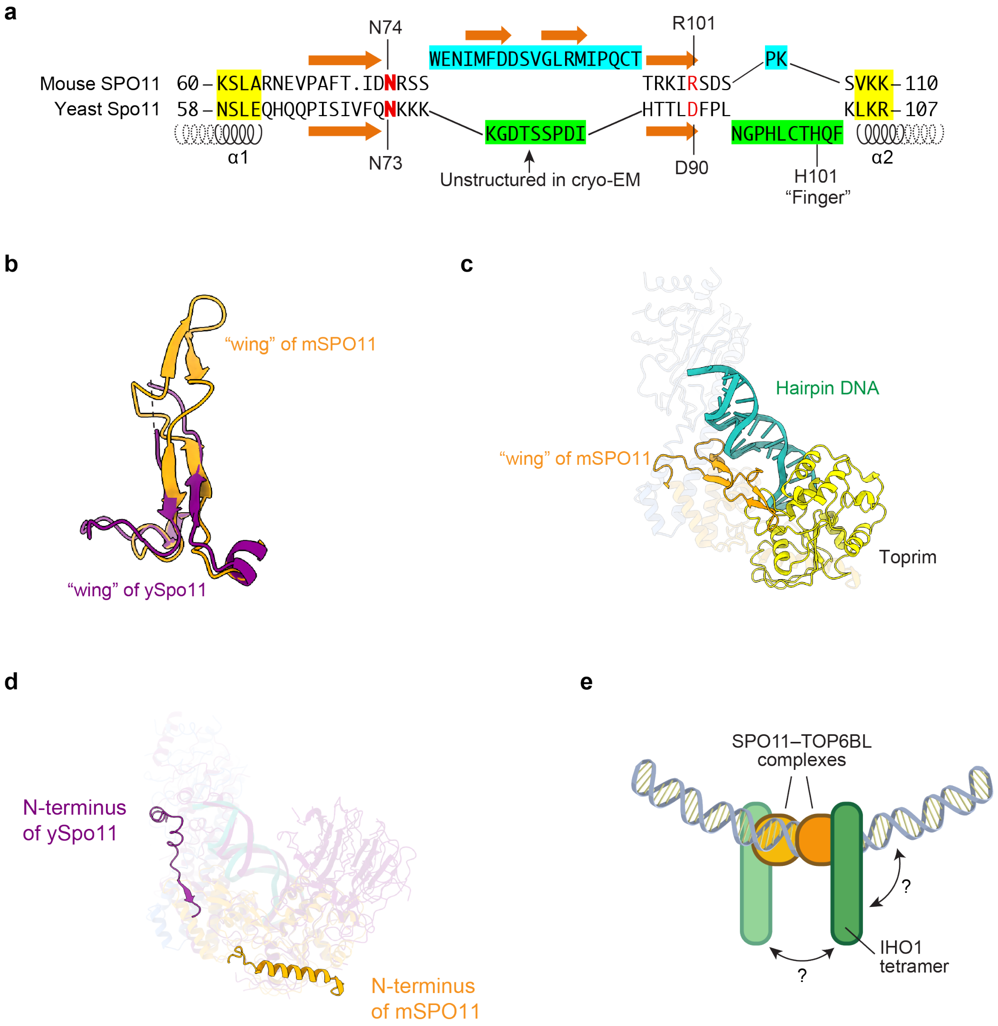

**Extended Data Fig. 8 | Structural distinctions between mouse and yeast SPO11/Spo11 proteins.**
**a,b**, Comparison of the “wing” segments of the mouse SPO11 and yeast Spo11 WH domains, from their respective cryo-EM structures (this study and ref.[15]). Panel a shows a structure-based sequence alignment. Beta strands (orange arrows) and alpha helices (black coiled lines and yellow highlighting) are indicated. Panel b compares the structures. The dashed line indicates a section of the yeast protein sequence that could not be resolved in the cryo-EM density map.
**c**, Configuration of the mouse WH domain wing in context, showing its proximity to the DNA and its approach to the Toprim domain (yellow).
**d**, Distinct paths adopted by the N-terminal helices of yeast Spo11 and mouse SPO11.
**e**, Schematic cartoon (not to scale) showing a hypothetical scenario in which a pair of IHO1 tetramers braces a pair of SPO11–TOP6BL complexes on DNA, thereby fostering formation of a cleavage-competent dimer.

### Extended Data Table 1 | Oligonucleotides used in this study

| **Oligo** | **Sequence** |
| --- | --- |
| cb957 | TAGCAATGTAATCGTCTATGACGTTAACGTCATAGACGATTACATTGC |
| ZL1021 | CAACGAAAAATCGTTGTTACGAAGCATACCCAAACACTTCCCAAAAGGGAAGTGTTTGGGTATGCTTCGTAA |
| ZL1138 | Cy3-GAACCGGAGCTGAATGAAGCCATACCAAACGACGAGCGTGACAC |
| ZL1139 | Cy5-GTGTCACGCTCGTCGTTTGGTATGGCTTCATTCAGCTCCGGTTC |
| ZL1140 | Cy3-TCCAAGATGGATGGTGGTAGGGAAGTGTTTGGGCATGCCTCGTAACAACGAACACCGATGAAGAATAATA |
| ZL1141 | Cy5-TATTATTCTTCATCGGTGTTCGTTGTTACGAGGCATGCCCAAACACTTCCCTACCACCATCCATCTTGGA |

**Extended Data Table 2 | Cryo-EM data collection, refinement and validation statistics**

| | SPO11-TOP6BL-DNA complex (State I) (EMD-76652) (PDB 12OV) | SPO11-TOP6BL-DNA complex (State II) (EMD-76657) (PDB 12PA) |
| --- | --- | --- |
| **Data collection and processing** | | |
| Magnification | 165,000 | 165,000 |
| Voltage (kV) | 300 | 300 |
| Electron exposure (e–/$Å^2$) | 60 | 60 |
| Defocus range (μm) | -1.0 to -2.0 | -1.0 to -2.0 |
| Pixel size (Å) | 0.725 | 0.725 |
| Symmetry imposed | C1 | C1 |
| Initial particle images (no.) | 2,193,210 | 2,193,210 |
| Final particle images (no.) | 141,381 | 120,513 |
| Map resolution (Å) | 3.2 | 5.9 |
| FSC threshold | 0.143 | 0.143 |
| Map resolution range (Å) | 3.0-5.0 | 6.5-10.5 |
| **Refinement** | | |
| Initial model used (PDB code) | AF3 model | AF3 model |
| Map sharpening *B* factor ($Å^2$) | -4.85 | -289.9 |
| Model composition | | |
| Non-hydrogen atoms | 5887 | 7290 |
| Protein residues | 666 | 851 |
| Ligands | 31 | 31 |
| *B* factors ($Å^2$) | | |
| Protein | 144.19 | 720.88 |
| Ligand | 127.81 | |
| R.m.s. deviations | | |
| Bond lengths (Å) | 0.005 | 0.007 |
| Bond angles (°) | 1.111 | 1.125 |
| Validation | | |
| MolProbity score | 2.23 | 1.65 |
| Clashscore | 4.91 | 7.27 |
| Poor rotamers (%) | 3.37 | 0.12 |
| Ramachandran plot | | |
| Favored (%) | 89.11 | 96.33 |
| Allowed (%) | 10.43 | 3.43 |
| Disallowed (%) | 0.46 | 0.24 |

### Supplementary Video

**Movie 1**: Cryo-EM structures of SPO11–TOP6BL–DNA complexes (state I)

**Movie 2:** Comparison of two states of mouse SPO11–TOP6BL–DNA complexes
